# A temporally regulated interaction between YTHDF2 and a viral nuclease reduces Kaposi’s sarcoma-associated herpesvirus RNA synthesis

**DOI:** 10.64898/2026.12.08.772347

**Authors:** Rakesh Sarkar, Aaron Mendez, Sherzod Tokamov, Sahil B. Shah, Britt A. Glaunsinger

**Author notes:** Correspondence (B. A. Glaunsinger).

## Abstract

Here, we reveal that the cellular m⁶A reader protein YTHDF2 functions as a stage-specific antiviral regulator of a human gammaherpesvirus-encoded nuclease. By engineering a degron tag at the endogenous YTHDF2 locus to enable acute protein depletion, we found that YTHDF2 plays a pro-viral role early but an antiviral role at the mid-stage of the Kaposi’s sarcoma-associated herpesvirus (KSHV) lytic cycle. This antiviral activity was linked to the interaction of YTHDF2 with the KSHV-encoded bifunctional nuclease SOX. We mapped the YTHDF2-SOX interaction interface, showing that an unstructured region within the YTHDF2 amino terminal domain bound residues within the SOX active site, thereby impairing SOX catalytic activity. Notably, this did not restrict SOX-induced mRNA decay but instead reduced KSHV RNA synthesis. YTHDF2 enhanced SOX DNA binding in vitro, suggesting that a DNA-associated, nuclease-restrained SOX-YTHDF2 complex impedes KSHV transcription. These findings extend YTHDF2’s antiviral functions beyond m⁶A-dependent RNA decay to time- and activity-specific restriction of a multifunctional viral nuclease.

## INTRODUCTION

Virus replication requires precise coordination between viral proteins and host factors, whose interactions can change dynamically as infection progresses. Host factors can therefore exert temporally distinct effects on viral replication, functioning as proviral or antiviral regulators depending on the stage and molecular context of infection. This dynamic regulation is particularly important for multifunctional viral proteins, whose activities must be coordinated throughout the viral life cycle. Acute depletion of cellular factors at defined stages of infection provides a powerful approach to uncover functions of dynamic virus-host interactions that may be masked by constitutive perturbation.

One example of a multifunctional viral protein with temporally and spatially distinct roles is the Kaposi’s sarcoma-associated herpesvirus (KSHV) nuclease SOX. SOX is a member of the PD(D/E)xK type II restriction endonuclease superfamily and can target both mRNA and DNA, though with different kinetics and in different subcellular locations (1–5). Beginning early in the KSHV lytic cycle, SOX functions as an mRNA endonuclease and broadly degrades cytoplasmic mRNAs (6–8). This promotes a ‘host shutoff’ phenotype, likely enhancing immune evasion and facilitating resource reallocation for viral use (9–11). Specific RNA modification and RNA binding proteins can reduce transcript susceptibility to SOX cleavage, providing mechanisms to tune its activity (12–14). During KSHV DNA replication, which begins mid-lytic cycle, SOX additionally functions in the nucleus as a DNase to facilitate viral genome processing (15, 16).

Despite these distinct temporal and spatial activities, how SOX is regulated as KSHV lytic replication progresses is not well understood. To identify candidate cellular regulators, we profiled SOX-associated proteins and identified the N⁶-methyladenosine (m⁶A) reader YTHDF2 as a direct host interactor. YTHDF2 is best characterized as an m6A reader that regulates RNA stability and turnover through recruitment of cellular RNA-decay machinery (17–19). During KSHV lytic replication, prolonged siRNA-mediated depletion of YTHDF2 has revealed seemingly opposing phenotypes, as it can enhance viral transcript degradation and promote expression of the master KSHV lytic transactivator ORF50 (RTA) (20, 21). YTHDF2 may therefore exert context-dependent effects on the KSHV lifecycle.

Here, we show that YTHDF2 binds SOX catalytic site residues and inhibits SOX nuclease activity in vitro. Acute depletion of endogenous YTHDF2 using a degron system revealed temporally distinct functions during KSHV lytic replication: YTHDF2 promotes viral replication early but becomes antiviral only during the mid-lytic phase. During the antiviral phase, YTHDF2 reduces viral RNA accumulation both by promoting the turnover of viral transcripts and limiting viral RNA synthesis. The latter activity depends specifically on the YTHDF2-SOX interaction, whereas the effect on viral RNA stability appears independent of SOX binding. Notably, the SOX-YTHDF2 interaction does not substantially affect canonical SOX-mediated host shutoff. Instead, in vitro assays revealed that YTHDF2 shifts SOX toward a DNA-bound but nuclease-restrained state, suggesting a model in which the SOX-YTHDF2 complex limits viral RNA synthesis by binding nonproductively to KSHV DNA.

## RESULTS

### The m^6^A reader YTHDF2 is a direct host interactor of KSHV nuclease SOX

To identify potential host regulators of the KSHV SOX nuclease, we performed immunoprecipitations (IPs) in triplicate using an affinity-purified anti-SOX antibody, followed by liquid chromatography-tandem mass spectrometry (LC-MS/MS). We used both SOX-transfected 293T cells and lytically reactivated iSLK.BAC16 cells, a renal carcinoma cell line stably harboring latent KSHV that can be reactivated to the lytic cycle upon doxycycline (dox)-mediated induction of the KSHV lytic transactivator ORF50 and sodium butyrate treatment (22, 23). Comparative analysis of these datasets revealed a shared set of high-confidence host proteins that reproducibly interacted with SOX and were associated with diverse biological processes, including ribosome biogenesis, mRNA quality control, DNA damage responses, tRNA processing, and mRNA splicing (Figure 1A).

**Figure 1.**
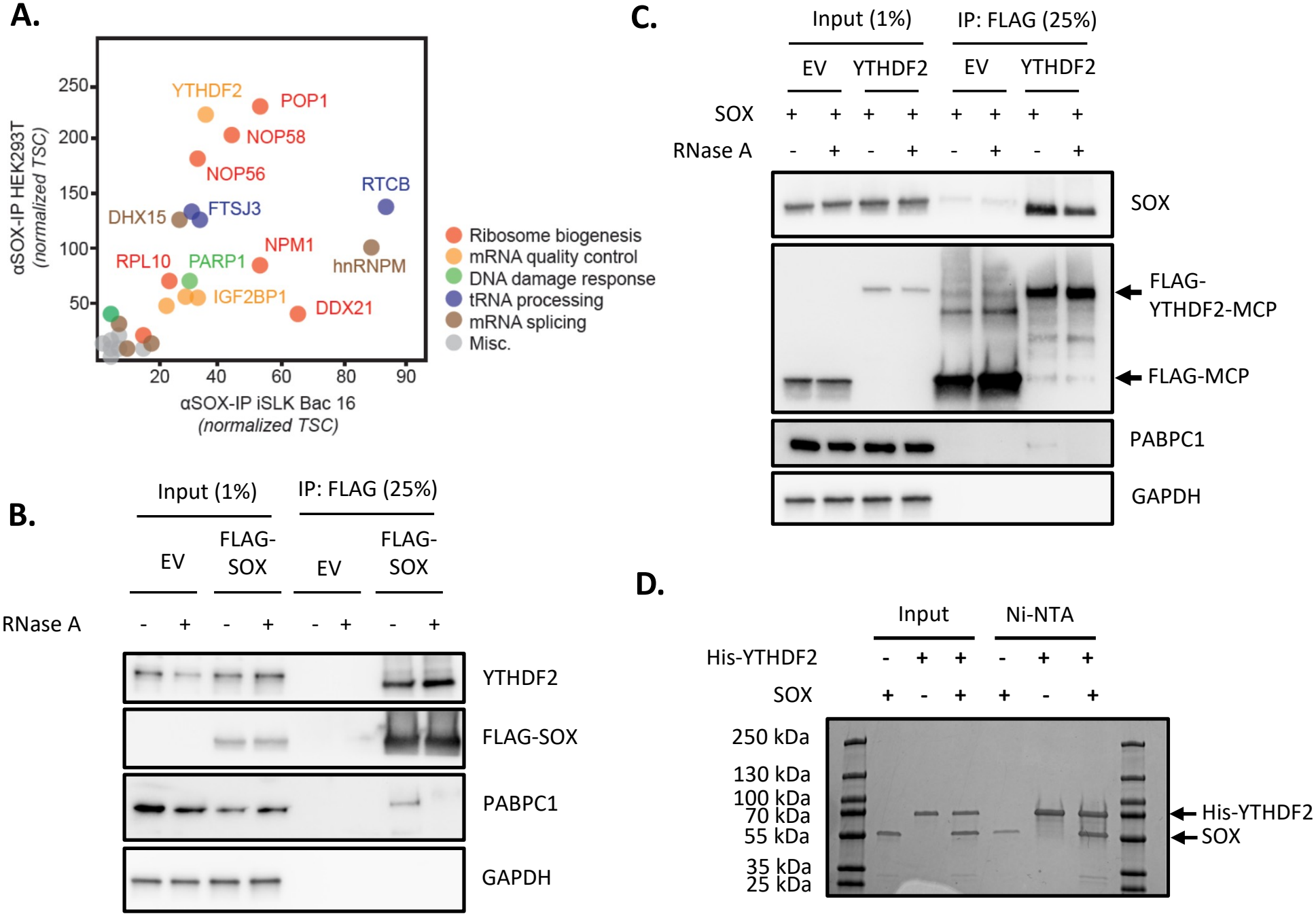
YTHDF2 directly interacts with KSHV SOX. (**A**) High-confidence SOX interactors identified in a-SOX IP/MS experiments from both SOX-transfected 293T cells and lytically reactivated iSLK.BAC16 cells. (**B**) 293T cells were transfected with empty vector (EV) or FLAG-SOX, and a co-IP was performed +/- RNase A treatment using anti-FLAG magnetic beads, followed by western blotting with the indicated antibodies. (**C**) 293T cells were transfected with plasmids expressing SOX and FLAG-MCP (EV) or FLAG-YTHDF2-MCP (YTHDF2), and a co-IP was performed +/- RNaseA treatment using anti-FLAG beads, followed by western blotting with the indicated antibodies. In *B* and *C*, PABPC1 serves as a positive control for RNase A sensitivity, and GAPDH is a negative control. (**D**) Recombinant SOX and His-YTHDF2 were incubated together in 1:1 molar ratio, followed by affinity capture of YTHDF2 using Ni-NTA agarose beads. Co-captured SOX was analyzed by SDS-PAGE and GelCode blue staining.

Among these, we focused on YTHDF2, a predominantly cytoplasmic reader of the m⁶A RNA modification (Figure 1A). YTHDF2 binding to m⁶A-modified sites in an RNA promotes degradation of the transcript by engaging the cellular mRNA decay machinery (17–19). Given that both YTHDF2 and SOX function in mRNA decay, we initially hypothesized that their interaction may modulate RNA abundance during KSHV infection.

SOX and YTHDF2 are RNA binding proteins. To determine whether their interaction is bridged by RNA, reciprocal co-IP assays were performed in the presence or absence of RNase A in transfected 293T cells (Figure 1B, C) and in lytically reactivated iSLK.BAC16 cells (Figure S1). In both cell types, the interaction was observed when either YTHDF2 or SOX was used as the bait and was not disrupted by RNase A treatment, unlike the RNase-sensitive interaction with cytoplasmic poly(A) binding protein (PABPC1). We also performed an *in vitro* affinity pulldown assay with purified SOX and His-tagged YTHDF2, which showed SOX enrichment in the pulldown of His-YTHDF2 (Figure 1D). Thus, SOX directly interacts with YTHDF2 independently of RNA.

### Residues within the YTHDF2 N-terminal domain interact with SOX and are predicted to engage its active site

YTHDF2 consists of 579 amino acids, comprising a largely unstructured N-terminal domain (NTD, 380 aa) rich in proline, glutamine, and asparagine residues, and a more structured C-terminal YTH domain (199 aa) (Figure S2A). The YTH domain mediates direct recognition of m⁶A, whereas the NTD serves as a platform to recruit mRNA decay factors that target m⁶A-modified transcripts (17–19). To identify the YTHDF2 domain responsible for binding SOX, we cloned full-length YTHDF2 (FL-YTHDF2), the NTD (NTD-YTHDF2), and the CTD (CTD-YTHDF2) with a FLAG tag at the N-terminus (Figure S2B). We also included an MS2 coat protein (MCP) tag at the C-terminus to improve expression and stability, particularly of the unstructured NTD. FLAG IPs from 293T cells co-transfected with SOX and these constructs revealed that the N-terminal domain of YTHDF2 mediates its interaction with SOX (Figure 2A). To further refine the region of NTD-YTHDF2 responsible for SOX binding, we generated a series of fragments spanning the NTD as well as deletion mutants encompassing these regions (Figure 2B, S2B). Co-IPs with these constructs revealed that YTHDF2 NTD residues 51-100 and, to a lesser extent, 201-300, coordinate its interaction with SOX (Figure 2B, S2B-D).

**Figure 2.**
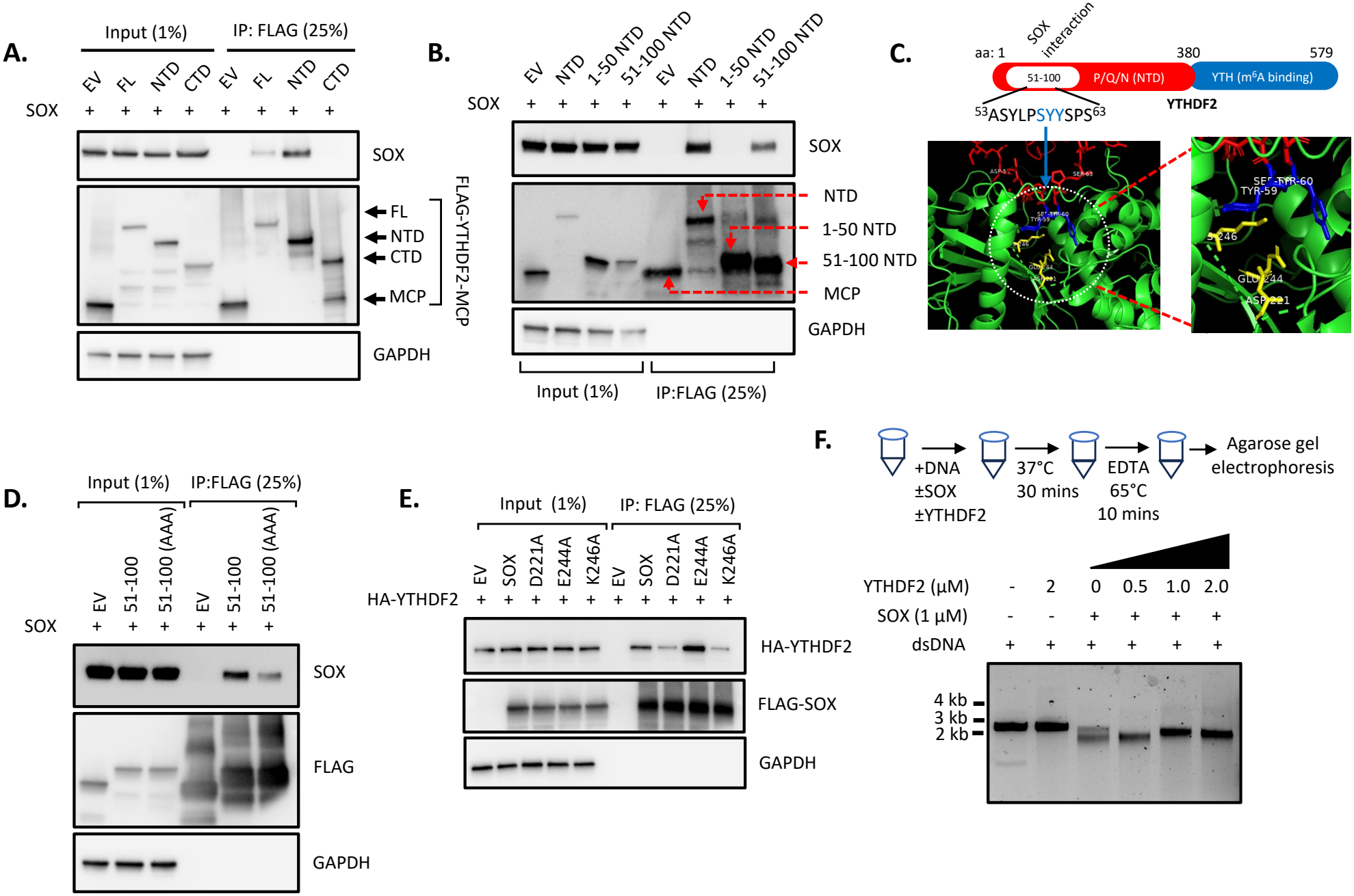
YTHDF2 NTD mediates interaction with SOX catalytic residues. (**A, B**) 293T cells co-expressing SOX and the indicated YTHDF2 constructs were subjected to IP with anti-FLAG magnetic beads and western blotting with the indicated antibodies. (**C**) AlphaFold-based structural model of the SOX-YTHDF2 1-100 NTD complex, with the enlarged region showing YTHDF2 residues 53-63 intercalating into the SOX catalytic triad (D221, E244, K246). (**D**) 293T cells were co-transfected with plasmids expressing SOX and the YTHDF2 51-100 fragment, either wild type or S58A/Y59A/Y60A (AAA), and subjected to IP with anti-FLAG magnetic beads and western blotting with the indicated antibodies. (**E**) 293T cells co-transfected with HA-YTHDF2 and each FLAG-SOX mutant were subjected to anti-FLAG IP and western blotting with the indicated antibodies. (**F**) SOX exonuclease activity was measured on a linear dsDNA duplex with increasing concentration of YTHDF2.

We next applied AlphaFold2-based structural modeling to predict the interaction interface between SOX and the 1-100 aa of YTHDF2. SOX was predicted with high confidence (mean pLDDT 88.6), whereas the YTHDF2 1-100 aa was predicted with low confidence (pLDDT < 50), consistent with an intrinsically disordered region. The model was therefore used only to guide mutagenesis. The model predicted that residues 53-63 of YTHDF2 (within the validated aa 51-100 interaction domain) form a loop that inserts into the catalytic cleft of SOX (Figure 2C). Three hydroxyl-containing residues within this loop, Ser58, Tyr59, and Tyr60 (SYY), were positioned in close proximity to the SOX catalytic triad (Asp221, Glu244, and Lys246), which mediates both its RNase and DNase activities (16, 24). Mutation of these three YTHDF2 residues together (Ser58A/Tyr59A/Tyr60A; ‘AAA’), although not individually, reduced the interaction of the 51-100 aa fragment with SOX (Figure 2D, S2E).

To confirm the role of SOX catalytic residues in YTHDF2 binding, each was individually mutated to alanine (FLAG-tagged D221A, E244A, and K246A) and tested in co-IP assays with HA-YTHDF2 in 293T cells. Among these, the D221A and K246A mutations reduced YTHDF2 binding (Figure 2E). The requirement for these two SOX catalytic residues was specific, as additional SOX mutants that lie outside of the catalytic domain but nonetheless impair either its RNase (P176S, F179A) or DNase (Q129H) activity (3, 24) retained wild-type binding to YTHDF2 (Figure S2F). Thus, YTHDF2 interacts with SOX through two discrete domains, aa 201-300 and the SYY motif within aa 51-100, with the SYY residues predicted to engage the SOX catalytic pocket.

Given that the interaction involved SOX catalytic site residues, we next examined whether YTHDF2 affects SOX nuclease activity using an established in vitro assay with purified SOX protein and a dsDNA substrate (16). Indeed, the addition of purified YTHDF2 progressively reduced SOX-mediated degradation of the substrate in a dose-dependent manner (Figure 2F).

### YTHDF2 plays a dynamic role during KSHV lytic infection

YTHDF2 is essential for cell viability, making prolonged depletion difficult, and traditional knockdown approaches are limited by their lack of temporal precision. To overcome these limitations, we used the FKBP12^F36V^-based degron (dTAG) system to enable acute, reversible depletion of YTHDF2 (25). Using CRISPR-Cas9-mediated HDR (26, 27), we generated a homozygous iSLK.BAC16 knock-in line expressing YTHDF2 fused at its N-terminus to the FKBP12^F36V^ degron tag (Figure 3A). Treatment with the dTAG^V^-1 ligand, which recruits the VHL E3 ubiquitin ligase to the FKBP12^F36V^ tag, induced rapid and nearly proteasomal degradation of YTHDF2 within 30 minutes (Figure 3B, and S3A-C). Although the degron knock-in line exhibited a slight increase in latent KSHV genome copy number (Figure S3D), there was no difference in virion production (Figure S3E), and dTAG^V^-1 treatment did not impact KSHV production in the parental line lacking the degron tag (Figure S3F).

**Figure 3.**
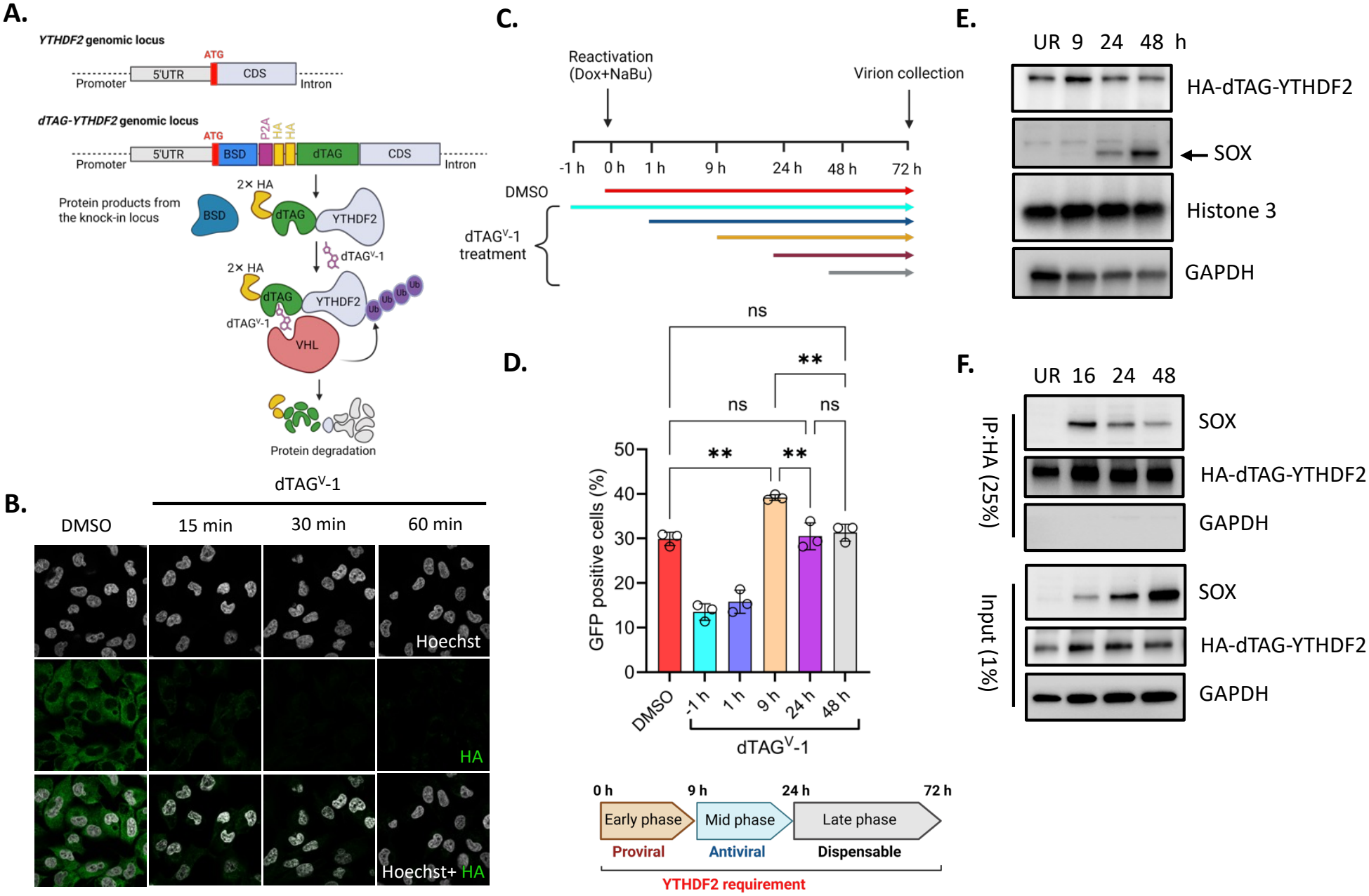
Stage-specific role of YTHDF2 during KSHV lytic replication. (**A**) Schematic of the generation of the dTAG-YTHDF2 iSLK.BAC16 knock-in line (https://biorender.com/ox9utux). (**B**) Immunofluorescence assay with HA antibody showing degradation of YTHDF2 in HA-dTAG-YTHDF2 iSLK.BAC16 cells at different time points following treatment with dTAG^V^-1 (500 nM) or DMSO control. Hoechst DNA stain was used to identify nuclei. (**C**) Experimental design for temporal degradation of YTHDF2 (https://biorender.com/jirz83r). (**D**) Infectious virions were measured at 72 h post-reactivation following YTHDF2 degradation at discrete infection windows. Data represent mean ± SD from three independent experiments. Statistical significance was determined using one-way ANOVA: **p < 0.01; ns, non-significant. (**E**) Western blot of SOX and YTHDF2 in whole-cell lysates of reactivated HA-dTAG-YTHDF2 iSLK.BAC16 cells at the indicated time points post-reactivation. GAPDH was used as a loading control. (**F**) YTHDF2 was immunoprecipitated with anti-HA magnetic beads from HA-dTAG-YTHDF2 iSLK.BAC16 cells at the indicated time points post-reactivation followed by western blotting with the indicated antibodies.

To define the role of YTHDF2 across the KSHV lytic cycle, we treated dTAG-YTHDF2 iSLK.BAC16 cells with dTAG^V^-1 at distinct time windows pre- or post-reactivation and measured virion production at 72 h by supernatant transfer assay (Figure 3C, D). Consistent with prior siRNA-mediated knockdown data (20), degradation of YTHDF2 initiated 1 h before or 1 h after reactivation (-1 h, +1 h) significantly reduced virion production relative to the DMSO control. This confirms that YTHDF2 is required for efficient lytic progression, including post-reactivation. In contrast, when YTHDF2 degradation was initiated 9 h post-reactivation, there was a modest but reproducible increase in virion production, suggesting that it is antiviral at mid-stages. Finally, YTHDF2 was dispensable for KSHV at later time points, as dTAG^V^-1 treatment initiated at 24 h or 48 h post reactivation had no effect on virion production. Thus, YTHDF2 functions in a stage-specific manner: it is proviral early in the KSHV lytic cycle (0-9 h), antiviral during the mid-phase (9-24 h), and dispensable during the late phase (24-72 h).

The proviral function of YTHDF2 during the early stages of KSHV lytic infection aligns with its established role in regulating expression of ORF50, the master regulator of the latent-to-lytic switch that initiates early gene transcription (20). However, the antiviral activity specifically at mid-stage infection was a new observation, and its timing coincided with the beginning of SOX expression at ∼9 h post-reactivation (Figure 3E). Co-IP analysis revealed that the YTHDF2-SOX interaction was strongest at 16 h post-reactivation, the midpoint of the antiviral window, but decreased by 48 h, despite continued accumulation of SOX throughout infection (Figure 3F). Thus, the peak YTHDF2-SOX interaction coincides with the antiviral window, suggesting it could underlie the antiviral phenotype.

### The YTHDF2-SOX interaction restricts KSHV infection

To test whether interaction with SOX is required for YTHDF2 antiviral activity, we generated a YTHDF2 variant selectively defective in binding the SOX active site. We introduced homozygous triple mutations within the SOX-binding loop (S58A/Y59A/Y60A) of the endogenous degron-tagged YTHDF2 using CRISPR-Cas9-mediated HDR (Figure 4A, S4A-C). The dTAG-YTHDF2^AAA^ mutant line had the expected partial reduction in the YTHDF2-SOX binding (Figure 4B). Some residual binding was anticipated, due to additional interactions outside the SOX active site (Figure 2).

**Figure 4.**
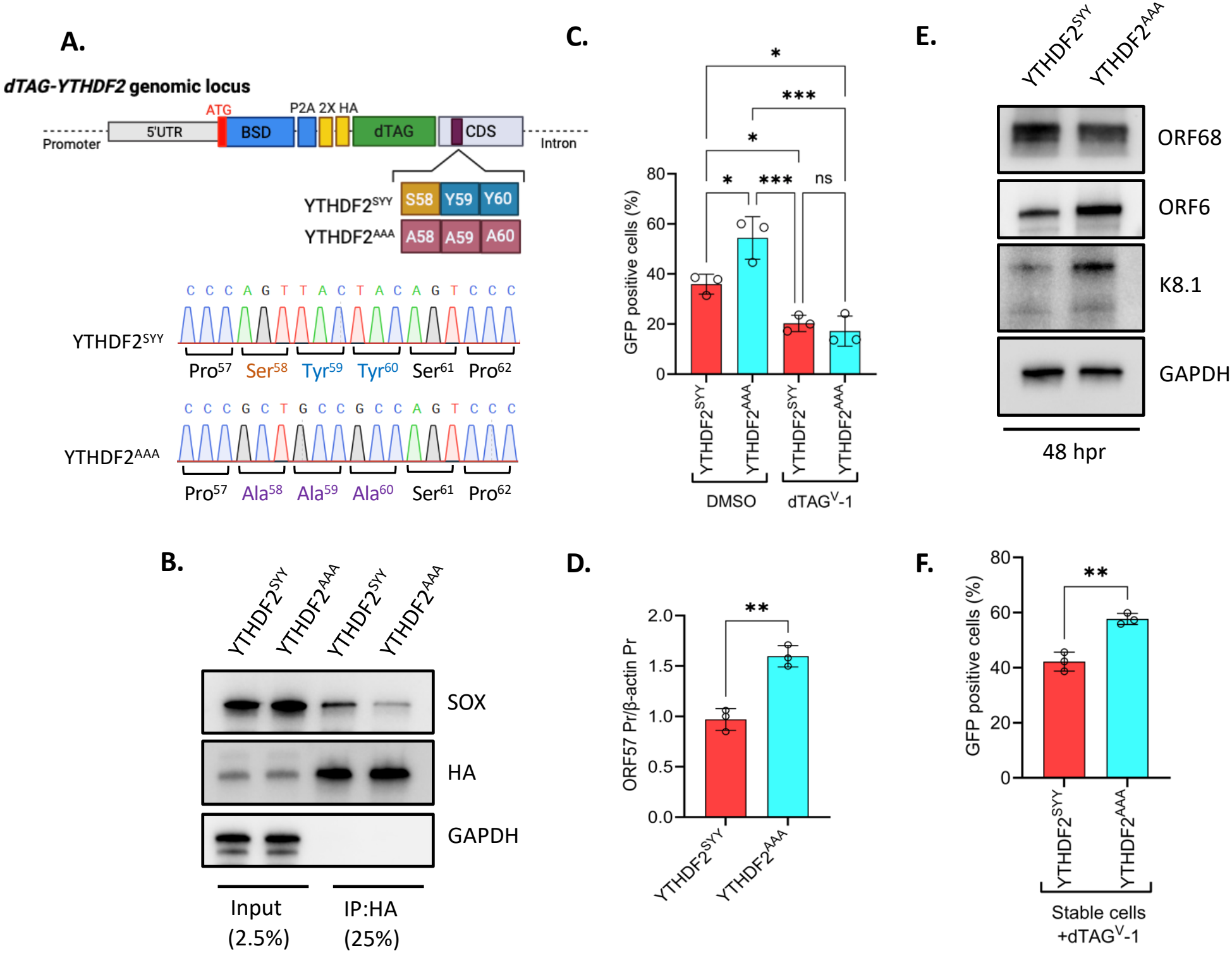
Disruption of the SOX-YTHDF2 interaction enhances KSHV lytic replication. (**A**) Schematic of CRISPR-Cas9-mediated introduction of S58A/Y59A/Y60A triple mutations in the HA-dTAG-YTHDF2 iSLK.BAC16 background and sequencing confirmation of homozygous S58A/Y59A/Y60A mutations in the HA-dTAG-YTHDF2^AAA^ iSLK.BAC16 line (https://biorender.com/mtnmxla). (**B**) Co-IP of YTHDF2 and SOX from lysates of HA-dTAG-YTHDF2^AAA^ and HA-dTAG-YTHDF2^SYY^ lines at 16 h post-reactivation. (**C**) Quantification of infectious virion production at 72 hours post-reactivation in HA-dTAG-YTHDF2^SYY^ and HA-dTAG-YTHDF2^AAA^ lines treated with DMSO or dTAG^V^-1 (500 nM). Data represent mean ± SD from three independent experiments. Statistical significance was determined using one-way ANOVA: *p < 0.05, ***p < 0.001; ns, non-significant. (**D**) Quantification of lytic KSHV genomic DNA in HA-dTAG-YTHDF2^SYY^ and HA-dTAG-YTHDF2^AAA^ lines at 48 h post-reactivation by qPCR. Viral and host DNA were detected using primers against the promoters of viral ORF57 and host β-actin gene, respectively. Viral DNA levels were normalized to the corresponding host DNA levels. Data represent mean ± SD of three independent experiments. Statistical significance was determined using an unpaired t-test: *p < 0.05, **p < 0.01. (**E**) Western blot analysis of the indicated KSHV proteins in dTAG-YTHDF2^SYY^ and dTAG-YTHDF2^AAA^ lines at 48 hours post-reactivation. (**F**) Quantification of infectious virion production at 72 h post-reactivation in HA-dTAG-YTHDF2 iSLK.BAC16 cells stably expressing FLAG-YTHDF2^SYY^ or FLAG-YTHDF2^AAA^, in the context of endogenous YTHDF2 degradation. Data represent mean ± SD of three independent experiments. Statistical significance was determined using an unpaired t-test: **p < 0.01.

Notably, cells containing YTHDF2^AAA^ produced significantly more infectious virions than the parental dTAG-YTHDF2 line (Figure 4C), suggesting that YTHDF2 binding the SOX active site residues is antiviral. Degradation of either WT or YTHDF2^AAA^ reduced virion output to similar extents, indicating that the difference in viral replication between these cell lines is specific to YTHDF2-SOX interaction (Figure 4C). The YTHDF2^AAA^ cells also showed higher levels of lytic viral DNA, as well as some viral proteins (ORF6, K8.1), compared to the WT-YTHDF2 parental line at 48 hours post-reactivation (Figure 4D, E), even though there was no significant difference in latent KSHV genome copy numbers (Figure S4D).

To rule out the possibility that the enhanced virion production observed in the dTAG-YTHDF2^AAA^ line resulted from clonal variation or genetic drift, we generated two independent iSLK.BAC16 polyclonal cell populations stably expressing either WT FLAG-YTHDF2^SYY^ or mutant FLAG-YTHDF2^AAA^ in the dTAG-YTHDF2^SYY^ background by lentiviral transduction (Figure S4E). We then depleted endogenous YTHDF2 using dTAG^V^-1 and compared virion production between the two stable lines. In agreement with the clonal cell line data, exogenous expression of FLAG-YTHDF2^AAA^ resulted in significantly more infectious virions compared with exogenous expression of WT FLAG-YTHDF2^SYY^ (Figure 4F). Collectively, these data indicate that the YTHDF2-SOX interaction is antiviral.

### YTHDF2 does not affect SOX-induced host shutoff

SOX catalytic activity reduces host gene expression via mRNA decay in the cytoplasm (6, 7) and promotes viral genome replication and gene expression in the nucleus (15, 16). Using cell fractionation, we observed that YTHDF2 and SOX were present both in the cytoplasm and nucleus of lytically reactivated cells (Figure S5A).

To determine whether YTHDF2 regulates infection-induced changes to cellular gene expression, we performed RNA-seq on total RNA isolated from dTAG-YTHDF2 iSLK.BAC16 cells 24 h post reactivation, with or without YTHDF2 degradation during the 9-24 h lytic window (Figure S5B). Surprisingly, YTHDF2 degradation did not significantly alter host gene expression in reactivated cells (Figure 5C), arguing against a role in regulating SOX-induced host shutoff.

**Figure 5.**
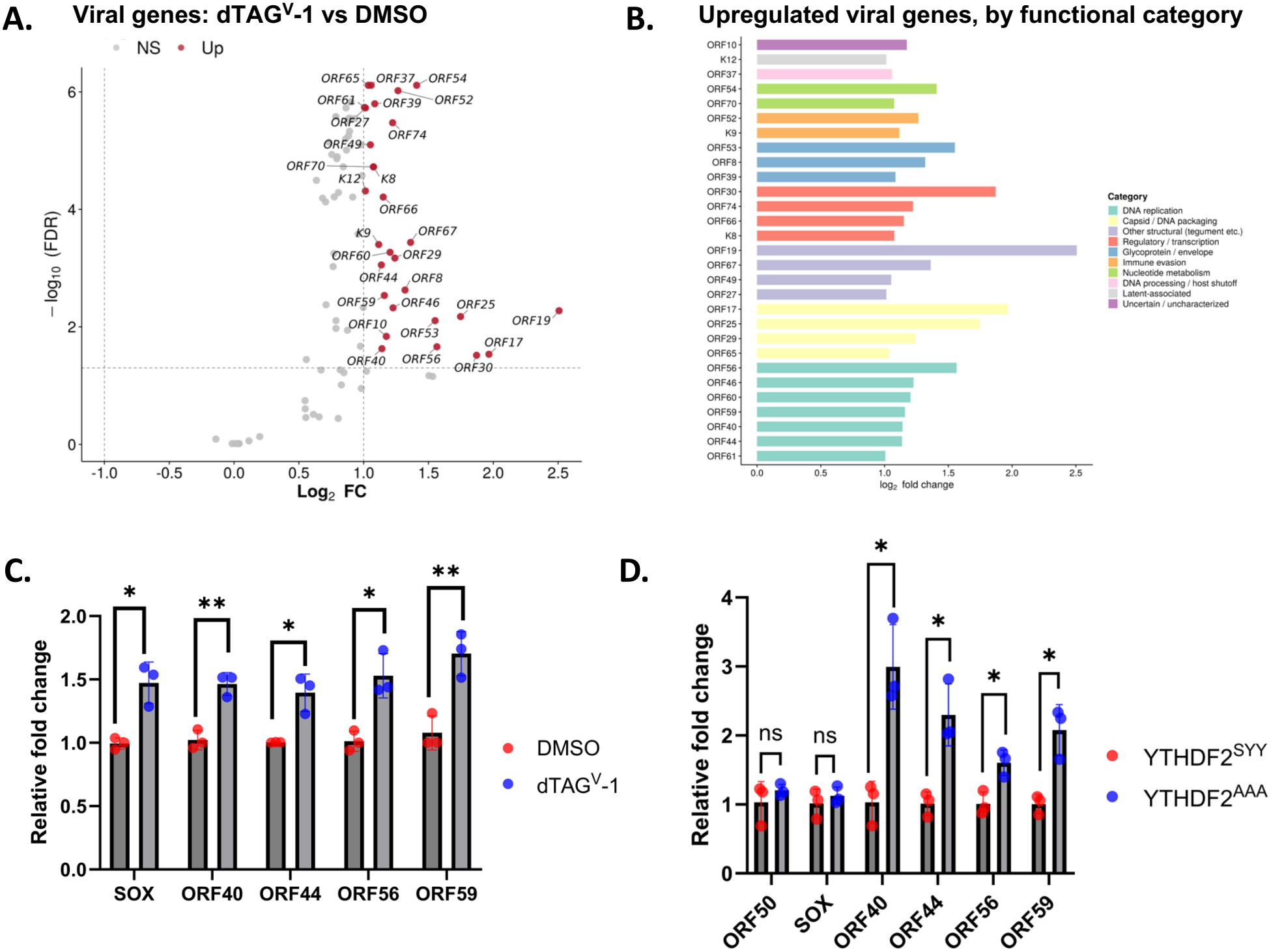
The YTHDF2-SOX interaction suppresses viral gene expression. (**A**) Volcano plot showing differential viral gene expression in reactivated dTAG-YTHDF2 iSLK.BAC16 cells at 24 h, treated with dTAG^V^-1 vs DMSO during the antiviral window. Significantly upregulated viral genes are highlighted in red. Differentially expressed genes were defined as those with an FDR < 0.05 and log₂(FC) ≥ 1.0. (**B**) Functional classification of the 29 KSHV genes upregulated following YTHDF2 degradation, with corresponding fold changes. (**C**) RT-qPCR analysis of viral genes in dTAG-YTHDF2 iSLK.BAC16 cells at 24 h, treated with dTAG^V^-1 or DMSO during 9-24 h window. The gene expression was normalized to 18S rRNA. (**D**) Viral gene expression analysis in dTAG-YTHDF2^SYY^ and dTAG-YTHDF2^AAA^ lines at 24 h post-reactivation by RT-qPCR, normalized to 18S rRNA. Data in *C* and *D* represent mean ± SD of three independent experiments. Statistical significance was determined using an unpaired t-test: *p < 0.05, **p < 0.01; ns, non-significant.

We also more directly tested whether YTHDF2 affects SOX-mediated cellular mRNA depletion in 293T cells, in the absence of other viral contributions to host shutoff. We generated a homozygous dTAG-YTHDF2 293T cell line (Figure S5D) and performed RNA-seq following FLAG or FLAG-SOX expression in the presence or absence of YTHDF2 degradation (Figure S5E). As expected, FLAG-SOX strongly reduced cellular gene expression compared with the FLAG control (Figure S5F). However, YTHDF2 degradation did not result in significant differential expression of host genes in SOX-expressing cells (Figure S5G). Consistent with the RNA-seq results, RT-qPCR analysis of SOX-targeted host genes showed no change following YTHDF2 degradation (Figure S5H). We therefore conclude that YTHDF2 does not substantially affect SOX-mediated host shutoff.

### The YTHDF2-SOX interaction reduces KSHV gene expression

Given that cellular gene expression was largely resilient to acute YTHDF2 depletion, we next analyzed KSHV gene expression in the iSLK.BAC16 RNA-seq dataset described above (Figure S5B). Notably, degradation of YTHDF2 during this antiviral window led to increased expression of 29 of the 84 KSHV genes detected by RNA-seq (Figure 5A, Table S5). Consistent with the mid-replication time window, the upregulated genes were generally those expressed with delayed early kinetics, whose functions include DNA replication, transcription, immune evasion, and packaging (Figure 5B). We validated the increased expression of 5 viral genes (SOX, ORF40, ORF44, ORF56, ORF59) by RT-qPCR (Figure 5C). Similarly, we confirmed increased expression of 4 KSHV genes at 24 h in the YTHDF2^AAA^ cells compared to WT YTHDF2^SYY^ cells, further indicating that the YTHDF2-SOX interaction reduces viral gene expression (Figure 5D). Importantly, ORF50 expression, which reflects the efficiency of lytic reactivation, was comparable between the two cell lines, indicating that the increased expression of these viral transcripts in YTHDF2^AAA^ cells was not due to more efficient lytic reactivation (Figure 5D). Together, these findings suggest that YTHDF2-SOX interaction exerts its antiviral function by reducing viral gene expression during the mid-stage of KSHV lytic infection.

### The YTHDF2-SOX interaction does not impact viral mRNA stability, but reduces transcription

To determine how the YTHDF2-SOX interaction reduced viral gene expression, we evaluated both viral RNA stability and transcription. YTHDF2 has previously been shown to target KSHV transcripts for degradation (21). Therefore, we first asked whether YTHDF2 destabilizes viral transcripts by measuring their half-life over a time course of actinomycin D (ActD) treatment, which halts transcription (Figure 6A). Acute YTHDF2 depletion at 9 h post-reactivation stabilized 3 of the 5 viral transcripts examined (Figure 6B-F), consistent with a role for YTHDF2 in promoting viral RNA decay. Importantly, however, when we performed the same half-life experiment in YTHDF2^SYY^ and YTHDF2^AAA^ cells, we observed no difference in transcript stability between the cell lines (Figure 6G-L). Thus, although YTHDF2 can promote KSHV mRNA decay, this activity is not influenced by its interaction with SOX.

**Figure 6.**
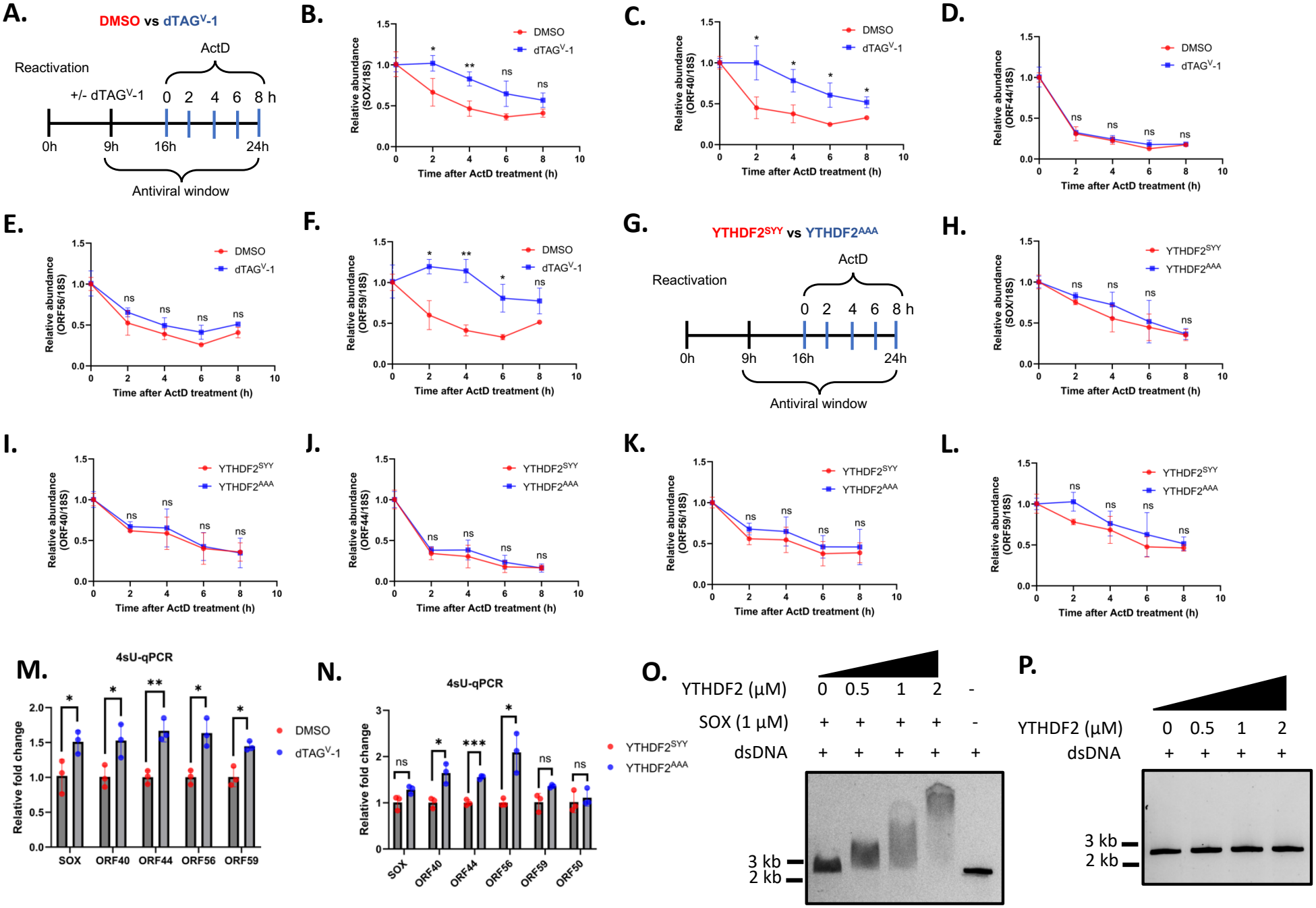
The YTHDF2-SOX interaction does not affect YTHDF2-mediated viral mRNA decay, but suppresses viral transcription. (**A**) Schematic of the experimental design for the viral RNA decay assay using an ActD chase in dTAG-YTHDF2 iSLK.BAC16 cells in the presence or absence of YTHDF2 degradation. (**B-F**) Relative abundance of SOX (B), ORF40 (C), ORF44 (D), ORF56 (E), and ORF59 (F) at the indicated time points following ActD treatment in the presence or absence of YTHDF2. (**G**) Schematic of the experimental design for the viral RNA decay assay using an ActD chase in dTAG-YTHDF2^SYY^ and dTAG-YTHDF2^AAA^ iSLK.BAC16 cells. (**H-L**) Relative abundance of SOX (H), ORF40 (I), ORF44 (J), ORF56 (K), and ORF59 (L) at the indicated time points following ActD treatment in dTAG-YTHDF2^SYY^ and dTAG-YTHDF2^AAA^ iSLK.BAC16 cells. Data in *B-F* and *H-L* represent mean ± SD of three independent experiments. Statistical significance was determined using an unpaired t-test: *p < 0.05, **p < 0.01; ns, non-significant. (**M**) RT-qPCR analysis of 4sU-labeled nascent viral transcripts in the presence or absence of YTHDF2 degradation. (**N**) RT-qPCR analysis of 4sU-labeled nascent viral transcripts in dTAG-YTHDF2^SYY^ and dTAG-YTHDF2^AAA^ iSLK.BAC16 cells. Data in *M* and *N* represent mean ± SD of three independent experiments. Statistical significance was determined using an unpaired t-test: *p < 0.05, **p < 0.01, ***p < 0.001; ns, non-significant. (**O**) DNA-binding assay showing SOX binding to linear dsDNA in the presence of increasing concentrations of YTHDF2. (**P**) DNA-binding assay showing YTHDF2 binding to linear dsDNA.

Next, we examined transcription during the antiviral window. Newly synthesized viral RNA was measured at 24 h post-reactivation using 4-thiouridine (4sU) pulse labeling with or without degradation of dTAG-YTHDF2 (Figure 6M). The 4sU uridine analog is incorporated into RNA during transcription, enabling separation of newly synthesized RNA from pre-existing RNA after biotinylation of 4sU and purification on streptavidin beads. Acute YTHDF2 depletion increased nascent viral RNA levels compared with DMSO-treated controls (Figure 6M), indicating that YTHDF2 reduces viral transcription during the antiviral phase. Unlike the RNA decay phenotype, this transcriptional suppression by YTHDF2 required the SOX interaction, as nascent RNA levels of 3 of the KSHV genes increased in YTHDF2^AAA^ SOX-binding mutant cells compared to WT YTHDF2^SYY^ cells (Figure 6N). In the other 2 genes (SOX, ORF59), the levels also increased, though the changes did not reach statistical significance.

To understand how the YTHDF2-SOX interaction might reduce viral transcription, we considered that SOX is a catalytically active DNA-binding protein and that YTHDF2 reduces its catalytic activity. There are numerous examples in which blocking catalysis of cellular nucleases converts a transient protein-DNA interaction into a long-lived complex that can act as a ‘roadblock’ or a dominant-negative competitor (28–31). In this vein, we hypothesized that YTHDF2 might stabilize a catalytically restrained SOX-YTHDF2 complex on viral DNA. Consistent with this model, we observed in an in vitro gel shift assay that the SOX-DNA association increased with increasing YTHDF2 concentrations (Figure 6O). YTHDF2 alone did not bind DNA (Figure 6P), suggesting that its association with DNA depends on SOX. These data are consistent with a model in which YTHDF2 forms an inhibitory complex with SOX on DNA, thereby impeding viral transcription. The observation that the YTHDF2-SOX interaction decreases at later times during KSHV replication (see Figure 3F) likely explains why this interaction is preferentially restrictive in the mid-lytic rather than the late-lytic cycle.

## DISCUSSION

Host factors can exert opposing effects on viral replication, making their contribution difficult to resolve through sustained depletion. Here, temporally resolved acute depletion of endogenous YTHDF2 revealed that it plays a proviral role at the early stages of KSHV reactivation, but subsequently becomes restrictive in the mid-phase of the lytic cycle and is dispensable at late times. The early proviral phase is likely due to its previously characterized role in promoting expression of the KSHV major lytic transactivator ORF50 (20). In contrast, we reveal here that during the restrictive phase, YTHDF2 limits viral RNA accumulation through two mechanistically separable activities: promoting viral transcript turnover, which occurs independent of SOX binding, and restricting nascent viral RNA production, which requires its interaction with SOX.

The attenuation of SOX-mediated *in vitro* DNA processing by YTHDF2, without a detectable change in its RNA decay-induced host shutoff, suggests differential regulation of SOX activity rather than its general inactivation. Although DNA and RNA cleavage require the same catalytic residues, additional residues contribute differently to substrate recognition and processing (3, 4, 16). Reduced YTHDF2 binding following mutation of two SOX catalytic residues is consistent with involvement of the catalytic region, although engagement of this region may not completely occlude the active site. For example, YTHDF2 could alter DNA positioning or processing without equivalently disrupting RNA cleavage. Host shutoff could also be sustained by a pool of SOX not associated with YTHDF2, even if binding inhibited both activities.

It has previously been shown that KSHV transcripts can be m⁶A-modified (20, 21), making them potential YTHDF2 targets. Our observation that the YTHDF2^AAA^ SOX-binding mutant destabilized viral transcripts similarly to WT YTHDF2 indicates that the SYY substitutions do not compromise the canonical YTHDF2 mRNA decay-promoting activity. It also suggests that binding to SOX does not prevent recruitment of YTHDF2 partners involved in mRNA decay. The YTHDF2 N-terminal domain serves as a platform for recruiting both SOX and RNA decay factors, including CNOT1, UPF1, and HRSP12 (17–19). However, SOX binding primarily involves residues 51-100, with a weaker contribution from residues 201-300, whereas the reported CNOT1- and UPF1-binding regions occupy distinct segments. Although HRSP12-binding regions partially overlap with those of SOX, different local determinants could permit simultaneous binding, or different YTHDF2 molecules could bind distinct sets of protein partners.

The increase in newly synthesized viral RNA in the YTHDF2^AAA^ SOX binding mutant without altered decay kinetics suggests that the YTHDF2-SOX interaction reduces viral transcription. Importantly, ORF50 expression was comparable between wild-type and mutant cells, indicating that this phenotype is not due to altered reactivation efficiency. Instead, we hypothesize that the YTHDF2-SOX complex binds KSHV DNA nonproductively, based on observations that YTHDF2 binding both decreases SOX catalytic activity and increases its DNA binding. This could reduce transcription via two non-mutually exclusive mechanisms. First, the SOX-YTHDF2 complex could serve as a roadblock, impeding RNA polymerase II activity. Indeed, there is significant precedent for catalytically impaired DNA-binding enzymes functioning as roadblocks or in a dominant-negative manner while bound to DNA, including dCas9, which is used for CRISPRi (28–31). Second, the cells expressing WT YTHDF2 had lower viral DNA levels than those expressing the SOX binding mutant YTHDF2^AAA^. This raises the possibility that reduced transcription in the WT cells could be due to fewer available templates. While it seems counterintuitive that YTHDF2 has no detectable effect during the 24-72 h late phase of the lytic cycle when most KSHV genome replication occurs, we note that both the abundance of YTHDF2 and its interaction with SOX decrease over this period. Coupled with the fact that YTHDF2 is present in limited amounts in the nucleus, this likely means that as DNA replication continues, its concentration becomes insufficient to have a measurable impact.

Collectively, our findings identify YTHDF2 as a stage-dependent regulator of KSHV replication. Temporally resolved depletion revealed opposing contributions during lytic progression, and our endogenous interaction-site mutagenesis separated viral transcript turnover from a noncanonical, SOX-associated restriction of viral RNA production. This functional separation indicates that YTHDF2 can regulate viral gene expression through distinct activities. The use of acute depletion approaches could also provide additional mechanistic insight into the diversity of pro- and anti-viral roles YTHDF2 has been documented to play in other DNA and RNA virus infections (32–36).

## MATERIALS AND METHODS

### Reagents and Antibodies

See Table S1.

### Cell culture, reactivation, and transfection

KSHV-infected iSLK.BAC16 cells (22, 23, 37) were cultured in DMEM (Gibco) supplemented with 10% FBS (Peak Serum), hygromycin (1 mg/mL; Fisher), and puromycin (1 µg/mL; Fisher), and maintained at 37°C in a humidified incubator with 5% CO₂. To induce lytic reactivation, iSLK.BAC16 cells at 70% confluency were treated with 5 µg/mL doxycycline (Sigma) and 1 mM sodium butyrate (Sigma). HEK293T (293T) and Lenti-X 293T cells (obtained from UC Berkeley Tissue Culture Facility) were maintained in DMEM supplemented with 10% FBS and transfected at ∼70% confluency with PolyJet (SignaGen Laboratories) or Lipofectamine 3000 (Fisher).

### Immunoprecipitations, mass spectrometry, and ComPASS analysis

Anti-SOX (ORF37) immunoprecipitations (IPs) for mass spectrometry analysis were performed in triplicate from extracts of 293T cells transiently expressing SOX or lytically reactivated iSLK.BAC16 cells. 293T cells at 70% confluency on a 15 cm dish were transfected with 15 µg of SOX-expressing plasmid using PolyJet, and cells were harvested 24 h post-transfection. iSLK.BAC16 cells growing on a 15 cm dish at 70% confluency were reactivated with 5 µg/mL doxycycline and 1 mM sodium butyrate, and cells were harvested 72 h post-reactivation. Cells were washed with cold PBS before being harvested for lysis for immunoprecipitation. Lysis for both conditions was performed in ∼2 mL lysis buffer containing 20 mM HEPES pH 7.5, 150 mM NaCl, 110 mM KOAc, 2 mM Mg(OAc)_2_, 0.5% NP-40 and protease inhibitors (Roche) at 4°C on a rotating wheel for 30 minutes. Lysates were then dounced to ensure complete lysis of cell pellets. Lysates were then cleared by centrifugation, passed through a 0.45 µm membrane filter, and incubated with a protein G-conjugated (Thermo Scientific) anti-SOX antibody for 3 h at 4°C. Beads were washed 4 times with lysis buffer in the absence of protease inhibitors. Anti-SOX protein complexes were eluted 2 times for a total volume of 200 µL using a buffer containing 0.2 M Glycine-HCl, adjusted to pH 2.5. The pH was then neutralized with 1M Tris-HCl (pH 9.5). Eluates were either analyzed by immunoblotting or further processed for multidimensional protein identification technology (MudPIT) mass spectrometry.

For mass spectrometry analysis, anti-SOX immunoprecipitates were precipitated with 20% trichloroacetic acid (TCA, Fisher) overnight at 4°C. Proteins were resolubilized and denatured in 8 M Urea (Fisher), 100 mM Tris (pH 8.5), followed by reduction with 5 mM TCEP (Sigma), alkylation with 10 mM iodoacetamide (Sigma), and overnight digestion with trypsin (0.5 mg ml^-1^, Fisher). Samples were analyzed by the Vincent J. Coates Proteomics/Mass Spectrometry Laboratory at UC Berkeley, and the data were analyzed using a custom Java script based on the ComPASS software suite (38). Three independent anti-SOX IPs were compared as replicates against the reference IPs. Thresholds for high-confidence interaction partners (HCIP) were the top 5% of interactors with the highest Z-scores and WD Scores. To narrow down putative SOX interactors, we compared the relative total spectral counts of each in the 293T transfection immunoprecipitates with those in the reactivated iSLK.BAC16 immunoprecipitates.

### Cloning and site-directed mutagenesis

The full-length YTHDF2 (FL-YTHDF2, 579 aa), the N-terminal domain (NTD, 1-380 aa), the C-terminal domain (CTD, 381-579 aa), and NTD subregions were cloned into pCDNA4 with an N-terminal 3×FLAG tag and C-terminal MCP tag using Gibson assembly. All the SOX mutants (P176S, F179A, Q129H, D221A, E244A, K246A) and YTHDF2 mutants (S58A, Y59A, Y60A) were generated by inverse PCR (39) and verified by whole-plasmid nanopore sequencing. All plasmids have been deposited on Addgene (Table S2; accession numbers pending).

### Generation of iSLK.BAC16 knock-in lines expressing degron-tagged wild-type YTHDF2^SYY^ and SOX-binding deficient YTHDF2^AAA^

An iSLK.BAC16 knock-in line expressing N-terminal degron-tagged (FKBP12^F36V^) YTHDF2 was generated by CRISPR-Cas9 mediated homology-directed repair (HDR) (26). The sgRNA targeting near the start-codon of YTHDF2 was designed using the UCSC Genome Browser and was synthesized from Integrated DNA Technologies (IDT) as a single RNA molecule (crRNA + tracrRNA). Recombinant *S. pyogenes* Cas9 nuclease was purchased from IDT. Donor plasmid was constructed by In-Fusion HD assembly of Eco53kI-digested pUC19 plasmid (Addgene), left (485 bp) and right (473 bp) YTHDF2 homology arms PCR-amplified from iSLK.BAC16 genomic DNA, and a Blasticidin-P2A-3×HA-dTAG (FKBP^F36V^) cassette PCR-amplified from pCRIS-PITCH-BSD-P2A-dTAG (Addgene).

Cas9 RNP complex was pre-assembled by incubating Cas9 nuclease (0.35 µL, 52 µM) with sgRNA (0.5 µL, 44 µM) in Buffer R (0.45 µL) for 10-15 min at room temperature. iSLK.BAC16 cells (1×10^6^) were resuspended in Buffer R (9 µL), mixed with Cas9 RNP (1 µL) and donor plasmid (1 µL, 2 µg/µL), and nucleofected using a Neon system (Thermo Fisher Scientific; 1100 V, 40 ms, 1 pulse). Cells were recovered in complete DMEM for two days under standard culture conditions and then selected with blasticidin (10 µg/mL) for 5-7 days. Surviving cells were single-cell-sorted into a 96-well plate using a BD FACSAria™ Fusion Cell Sorter (BD Biosciences) and expanded for 2-3 weeks. Clones were screened by genomic PCR, Sanger sequencing, and western blotting to confirm correct homozygous knock-in.

To generate iSLK.BAC16 line expressing SOX-binding deficient, degron-tagged YTHDF2 (YTHDF2^AAA^), we used the homozygous N-terminal degron knock-in iSLK.BAC16 line (described above) as the parental strain. Alanine substitutions (S58A, Y59A, Y60A) were introduced within the YTHDF2 N-terminal loop by CRISPR-Cas9 HDR. The sgRNA was designed using the UCSC Genome Browser and was synthesized by IDT as a single-guide RNA (crRNA + tracrRNA). A precursor donor DNA was constructed by In-Fusion HD cloning of Eco53kI-linearized pUC19 (Addgene) with a ∼1-kb YTHDF2 homology arm PCR-amplified from parental knock-in genomic DNA, positioning the target residues (S58, Y59, Y60) centrally.

The final donor plasmid was generated by inverse PCR-based site-directed mutagenesis of the precursor to introduce the three alanine substitutions. iSLK.BAC16 cells were nucleofected with Cas9 RNP and donor plasmid as described above, recovered for 2 days, and single-cell sorted. Following clonal expansion, homozygous mutants were identified by allele-specific PCR using a shared reverse primer paired with either wild-type or mutant-specific forward primers. Clones that showed amplification with mutant-specific primer set but not with wild-type-specific set were considered homozygous and confirmed their genomic mutation by Sanger sequencing.

Primers and sgRNAs used for the construction of donor plasmids are listed in **Table S3**.

### Generation of stable iSLK.BAC16 cell lines expressing YTHDF2 variants

Stable cell lines expressing either wild-type FLAG-YTHDF2^SYY^ or SOX-binding deficient FLAG-YTHDF2^AAA^ were generated by lentiviral transduction using degron-tagged YTHDF2^SYY^ cells as the parental line. Lentiviral particles were produced by co-transfecting Lenti-X 293T cells (70% confluence, 10-cm dish) with a third-generation packaging plasmid mix consisting of pMDLg/pRRE, pRSV-REV, and pMD2.G (5 µg total DNA, 1:1:1 ratio) together with 5 µg of either lenti-Cas9-YTHDF2^SYY^-ZeoR or lenti-Cas9-YTHDF2^AAA^-ZeoR using Lipofectamine 3000 (Thermo Fisher Scientific), according to the manufacturer’s instructions. After 48 h, culture supernatants containing lentiviral particles were collected, filtered through a 0.45 µm syringe filter (VWR), and used to transduce parental line at 50% confluency. Two days post-transduction, cells were selected in complete DMEM supplemented with 1 mg/ml zeocin for 10-15 days to establish stable cell lines. Expression of YTHDF2 in stable lines was confirmed by western blot with an anti-FLAG antibody.

### Quantification of infectious virion production

Culture supernatants from reactivated iSLK.BAC16 cells were collected at 72 h post-reactivation, passed through a 0.45 µm membrane filter, and used to infect 293T cells (1 × 10^6^) by spinfection at 1,000 × g for 2 h at room temperature. At 24 h post-infection, cells were trypsinized, washed twice with PBS, and fixed in 4% paraformaldehyde for 10 min. Fixed cells were washed twice with PBS, resuspended in FACS buffer (PBS + 1% FBS), and analyzed by flow cytometry (BD Accuri C6) to quantify GFP-positive infected 293T cells. Uninfected 293T cells served as a negative control for gating.

### Preparation of the cytoplasmic and nuclear fractions

Cytoplasmic and nuclear fractions from iSLK.BAC16 cells were prepared using the rapid, efficient, and practical (REAP) method as described previously (40). Briefly, cells (8 × 10^6^) were washed twice with ice-cold PBS and resuspended in 1 ml ice-cold PBS containing 0.1% NP 40. The suspension was triturated five times with a P1000 pipette tip, and 300 µl of the lysate was removed as the whole-cell fraction. The remaining lysate was centrifuged (10,000 rpm, 5-10 s), and 300 µl of the supernatant was collected as the cytoplasmic fraction. The nuclear pellet was washed once with 1 ml PBS containing 0.1% NP 40, then resuspended and sonicated in 100 µl of the same buffer to prepare the nuclear fraction.

### Co-immunoprecipitation (Co-IP)

For Co-IP of FLAG-tagged YTHDF2 or SOX from 293T or iSLK.BAC16 cells, cells (8 × 10^6^) were washed twice with ice-cold PBS and lysed in 400 µL of ice-cold lysis buffer (20 mM HEPES pH 7.5, 150 mM potassium acetate, 5 mM MgCl2, 5% glycerol, 0.5% NP-40, 1 mM DTT, 1:100 protease inhibitor cocktail) on a rotator (4°C, 30 min). Lysates were homogenized by 10 passes through a 1-mL syringe with a 25-G needle, clarified (15,000 × g, 15 min, 4°C), and filtered (0.45-µm syringe filter). Protein concentration was determined by Bradford assay (Bio-Rad). For Co-IP, 1 mg lysate was diluted to 1 mL with IP buffer (20 mM HEPES pH 7.5, 150 mM potassium acetate, 5 mM MgCl2, 5% glycerol, 1 mM DTT), precleared with Protein G magnetic beads (20 µL, 4°C, 2 h), and incubated overnight (4°C) with pre-washed anti-FLAG M2 magnetic beads (20 µL per sample). Beads were washed 4× with wash buffer (20 mM HEPES pH 7.5, 150 mM potassium acetate, 5 mM MgCl2, 1 mM DTT, 0.1% NP-40). FLAG-tagged proteins were eluted from beads by three sequential incubations (100 µL × 3) with FLAG peptide (500 µg/mL in PBS + 0.1% Triton X-100; 30 min, 30°C, 800-850 rpm). Eluates were pooled, precipitated with 20% TCA (60 µL, 4°C, overnight), washed with acetone (500 µL), and resuspended in 60 µL 1× Laemmli buffer. Western blots were performed using 10 µg input (1%) and 25% (15 µL) of IP for each sample.

### Western blotting

Whole-cell lysates were prepared in RIPA buffer (50 mM Tris-HCl pH 7.5, 150 mM NaCl, 2 mM EDTA, 1% Nonidet P-40, 1% SDS) supplemented with protease inhibitor cocktail (Roche). Protein concentrations were determined using a BCA assay (Thermo Fisher Scientific). Equivalent protein amounts (10-20 µg) were resolved by SDS-PAGE, transferred to PVDF membranes, and probed with antibodies listed in Table S1.

### RT-qPCR

Total cellular RNA was extracted with TRIzol, treated with TURBO DNase, and reverse transcribed (0.5-1.0 µg) using AMV reverse transcriptase and random 9-mer primers. qPCR was performed with gene-specific primers (Table S4) and PowerUp SYBR Green Master Mix on a QuantStudio 3 or 5 system. Transcript levels were normalized to 18S rRNA and then to the indicated control using the 2^−ΔΔCt^ method.

### RNA decay assay

Cells were treated with Actinomycin D (ActD; 5 µg/mL) to block transcription and harvested at 0, 2, 4, 6, and 8 h. Viral RNA was quantified by RT-qPCR, normalized to 18S rRNA and then to the 0 h time point (set to 1) using the 2^−ΔΔCt^ method.

### 4sU Labelling

At 24 h post-reactivation, cells were metabolically labeled with DMEM containing 500 µM 4-thiouridine (4sU; Sigma-Aldrich) for 45 min before RNA isolation with TRIzol. A total of 100 µg RNA was biotinylated in biotinylation buffer (10 mM Tris [pH 7.4], 1 mM EDTA) using 200 µg HPDP-biotin (EZ-link HPDP-biotin; Thermo Scientific). The reaction was incubated with constant rotation at room temperature for 2 h in the dark. Biotinylated RNA was subsequently extracted with phenol:chloroform and precipitated with isopropanol. The RNA pellet was resuspended in DEPC-treated water and mixed with 50 µl Dynabeads MyOne streptavidin C1 (Invitrogen) that had been pre-washed twice with 1× wash buffer (100 mM Tris [pH 7.5], 10 mM EDTA, 1 M NaCl, 0.1% Tween 20). Samples were rotated for 1 h at RT in the dark, then washed 3× with 65°C wash buffer and 3× with RT wash buffer. Biotinylated RNA was eluted from the beads using 100 mM DTT and subsequently precipitated with ethanol. Purified nascent RNA was used for RT-qPCR. The fold change in nascent viral transcripts was calculated using the 2^−ΔΔCt^ method, with viral transcript levels first normalized to 18S rRNA and subsequently normalized to the indicated control condition, which was set to 1.

### Immunofluorescence

iSLK.BAC16 degron knock-in lines expressing either WT YTHDF2^SYY^ or SOX-binding deficient YTHDF2^AAA^ were treated with dTAG^V^-1 ligand for the indicated times, washed twice with PBS, and fixed in 4% formaldehyde in PBS (10 min, RT). Cells were permeabilized/blocked (1 h, RT) in blocking buffer (0.25% Triton X-100, 0.5% BSA in TBST), and incubated overnight (4°C) with rabbit anti-HA (1:5,000) primary antibody in blocking buffer. After 3 × 15 min washes with blocking buffer, cells were incubated (2 h, RT) with Alexa Fluor 546-conjugated goat anti-rabbit secondary antibody (1:1,000). Following 3 additional 15 min washes with blocking buffer (RT), nuclei were counterstained with Hoechst, and images were acquired by confocal microscopy (Zeiss LSM 880).

### In vitro pull-down assay

Purified SOX (1.5 µg) and His-YTHDF2 (1 µg) were incubated together or individually in 200 µL of binding buffer (20 mM HEPES pH 7.5, 150 mM NaCl, 5 mM MgCl2, 0.05% NP-40, 1 mM DTT, 10% glycerol) at 4°C for 1 h. Meanwhile, Ni-NTA agarose beads (10 µL) were equilibrated and blocked with 200 µL of binding buffer (4°C, 30 min). The protein mixture was incubated with the prepared beads (4°C, 1 h), followed by three washes with 200 µL wash buffer (20 mM HEPES pH 7.5, 200 mM NaCl, 0.1% NP-40, 20 mM imidazole). Bound proteins were eluted by boiling (95°C, 10 min) with 40 µL of 2× Laemmli sample buffer and resolved by SDS-PAGE. Proteins were visualized using GelCode Blue stain.

### Deoxyribonuclease (DNase) and DNA binding assays

SOX DNase activity was measured in vitro using a 2.69 kb dsDNA substrate (pUC19 plasmid linearized with EcoRI) in the presence or absence of purified YTHDF2. Briefly, 10 µl of reaction buffer (20 mM HEPES pH 7.1, 70 mM NaCl, 2 mM MgCl2, 1 mM TCEP, 1% glycerol) containing 50 nM dsDNA and 1 µM of SOX was incubated with increasing concentration of purified FLAG-YTHDF2 at 37°C for 30 min. Reactions were stopped by the addition of 10 µl of STOP solution (95% formamide, 10 mM EDTA) and incubated at 65°C for 10 min. Samples were mixed with 2 µL of 6× purple loading dye and loaded onto a 0.8% agarose gel stained with a 1/10000 dilution of SYBR safe (Invitrogen) and visualized using a ChemiDocTM MP Imaging System (Bio-Rad). For the SOX-DNA binding assay, reactions were performed under the same conditions as described above, except that incubation was carried out at 25°C for 30 min. Following incubation, samples were mixed with 6× purple loading dye and analyzed by electrophoresis on a 0.8% agarose gel stained with SYBR Safe (Invitrogen).

### RNA-Seq

RNA-seq experiments were performed in biological triplicates. Total RNA was extracted using TRIzol (Invitrogen) according to the manufacturer’s instructions. RNA was treated with TURBO DNase, purified by phenol:chloroform extraction followed by isopropanol precipitation and 70% ethanol washing, and resuspended in RNase-free water. RNA concentration was measured by Qubit 3 Fluorometer with the Qubit RNA Broad Range (BR) Assay Kit (Invitrogen) and RNA integrity was assessed by a TapeStation system with High Sensitivity RNA ScreenTape (Agilent).

For RNA-seq of latent and reactivated iSLK.BAC16 cells, 1 µg of purified RNA from each condition was spiked with ERCC RNA Spike-in Mix (Invitrogen) according to the manufacturer’s instructions and submitted to Plasmidsaurus for sequencing. Libraries were prepared using a UMI-based, stranded mRNA-seq workflow and sequenced on an Illumina NovaSeq X Plus platform using asymmetric paired-end sequencing.

For RNA-seq analysis of 293T cells, libraries were prepared from 500 ng spiked RNA by the KAPA RNA Hyperprep Kit with RiboErase (Roche), with fragmentation at 94°C for 6 min, ligation with KAPA Unique Dual-Indexed adaptors (Roche), and amplification for 7 PCR cycles. Library quality was evaluated using a TapeStation system with High Sensitivity D1000 ScreenTape (Agilent). Libraries were quantified by qPCR, pooled by molarity and sequenced on an Illumina NovaSeq X 10B with 150 bp paired-end reads.

### RNA-seq data processing and differential gene expression analysis

RNA-seq data were processed on the Savio high-performance computing cluster at the University of California, Berkeley. Data from iSLK.BAC16 cells were processed using the Plasmidsaurus pipeline. Read quality was assessed using FastQC (v0.12.1), followed by poly-X trimming and quality filtering with fastp (v0.24.0). Reads were aligned to a combined human GRCh38, KSHV, and ERCC reference using STAR (v2.7.11b) (41). UMI-based duplicates were removed using UMIcollapse (v1.1.0), and gene-level counts were generated using featureCounts in forward-stranded mode, with fractional assignment of multimapping reads.

For 293T cells, raw paired-end reads were preprocessed using HTStream (v1.3.0), including quality and length filtering; removal of contaminant and ribosomal RNA reads; and trimming of adapters, poly(A/T) tails, and ambiguous nucleotides. Genome indices for the human GRCh38.p14 genome assembly (ensembl.org) were prepared using STAR (v2.7.11b) with GENCODE v49 annotations. Preprocessed reads were aligned with STAR and count files were generated for transcripts.

The differential gene expression analysis was conducted in RStudio using edgeR and limma with voom transformation as described in Law et al. 2016 (42). RNA seq read counts for host and viral genes were filtered to remove lowly expressed genes prior to normalization using the filterByExpr() R function. For each pairwise comparison, library size was calculated as the total read count across all different feature categories combined per sample, and a composition normalization factor was computed via TMM applied to the ERCC spike-in probes, then applied uniformly to the host or viral gene subset being analyzed. Differentially expressed genes were visualized as volcano plots generated in R using the ggplot2 package (43).

### Statistical analysis

Data are presented as mean ± SD (n = 3 independent experiments). Statistical significance was determined by unpaired two-tailed Student’s t-test and one-way ANOVA, with P value indicated as: *p < 0.05; **p < 0.01; ***p < 0.001; ****p<0.0001.

## ACKNOWLEDGEMENTS

We thank all members of the Glaunsinger lab for their helpful advice and feedback. We thank Lidia Llacsahuanga and Harriet Song for their careful reading of the manuscript. We thank the UC Berkeley QB3 Genomic Facilities (RRID:SCR_022170) for sequencing services. Graphical schematics created in BioRender.

## AUTHOR CONTRIBUTIONS

R.S., A.M., and B.A.G. conceived and designed the study. R.S. and A.M. performed the experiments. R.S., S.T., and S.B.S. analyzed the data. R.S. and B.A.G. wrote the manuscript. A.M., S.T., and S.B.S. reviewed and edited the manuscript.

## DATA AND CODE AVAILABILITY

RNA-seq data generated in this study have been deposited in the NCBI Gene Expression Omnibus (GEO) under accession number GSE353600.

