## Supplemental Files for "A temporally regulated interaction between YTHDF2 and a viral nuclease reduces Kaposi’s sarcoma-associated herpesvirus RNA synthesis"

Correspondence: glaunsinger@berkeley.edu (B. A. Glaunsinger)


#### Supplementary Figures

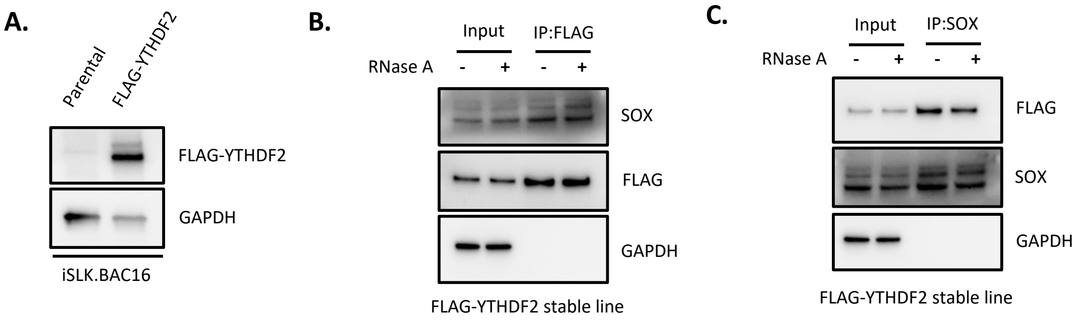


**Figure S1. | Validation of YTHDF2-SOX interaction in iSLK.BAC16 cells.** (**A**) Immunoblot confirming expression of FLAG-YTHDF2 in transduced iSLK.BAC16 stable cells. Lysates from parental iSLK.BAC16 cells and zeocin-selected FLAG-YTHDF2 transductants were immunoblotted with an anti-FLAG antibody. (**B**) YTHDF2 was immunoprecipitated using anti-FLAG magnetic beads from lysates of lytically reactivated iSLK.BAC16 stable cells (48 hpi), expressing FLAG-YTHDF2, in the presence or absence of RNase A treatment, and co-precipitated SOX was detected by western blot using an anti-SOX antibody. (**C**) SOX was immunoprecipitated using an anti-SOX antibody from lysates of lytically reactivated FLAG-YTHDF2 iSLK.BAC16 stable cells (48 h) in the presence or absence of RNase A treatment, and co-precipitated YTHDF2 was detected by western blot using an anti-FLAG antibody.

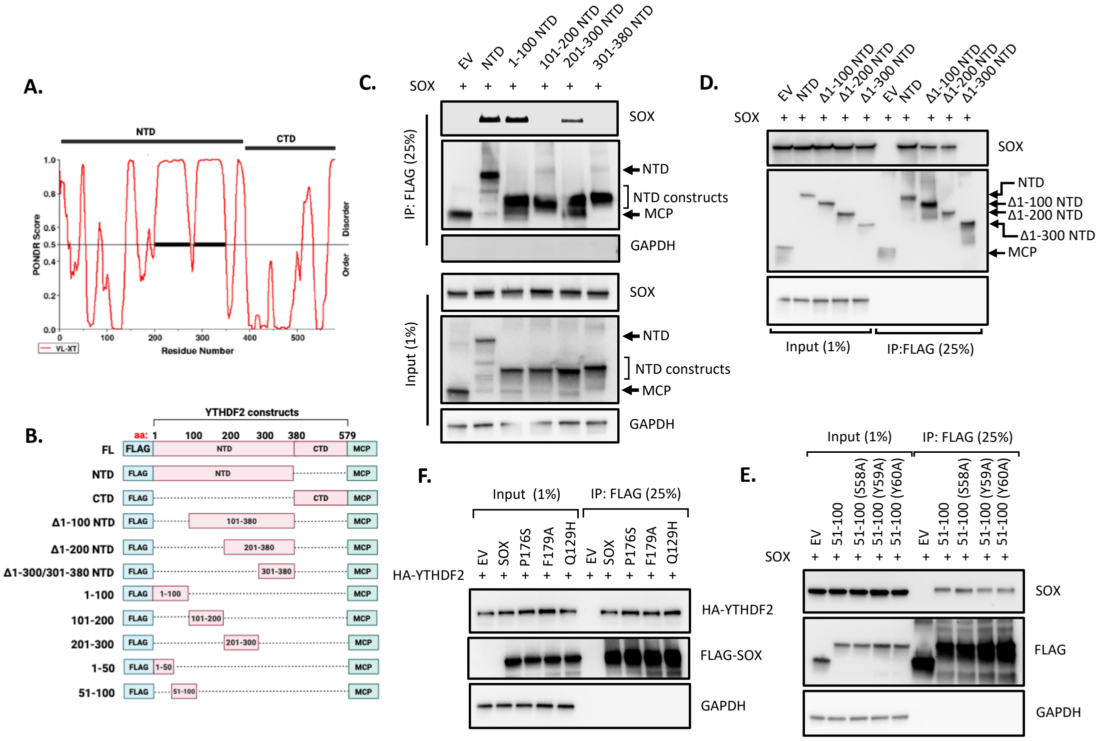



**Figure S2. |** Mapping the YTHDF2-SOX interaction interface. (**A**) YTHDF2 protein organization predicted using the PONDR VL-XT disorder prediction model, with the N-terminal (NTD) and C-terminal (CTD) domains indicated. (**B**) Schematic of the FLAG-YTHDF2-MCP constructs used in this study (https://biorender.com/bgi8por). (**C, D**) 293T cells co-expressing SOX and each FLAG-tagged NTD fragment were subjected to IP with anti-FLAG magnetic beads, followed by western blotting with the indicated antibodies. (**E**) 293T cells co-expressing SOX and the YTHDF2 51-100 aa fragment, either wild type or carrying single alanine substitutions at S58, Y59, or Y60, were subjected to anti-FLAG IP, followed by western blot with an anti-SOX antibody. (**F**) FLAG-tagged SOX mutants (P176S, F179A, Q129H) were immunoprecipitated from lysates of 293T cells co-expressing HA-YTHDF2 and each of FLAG-SOX mutant with anti-FLAG magnetic beads, followed by western blot with an anti-HA antibody to detect YTHDF2.

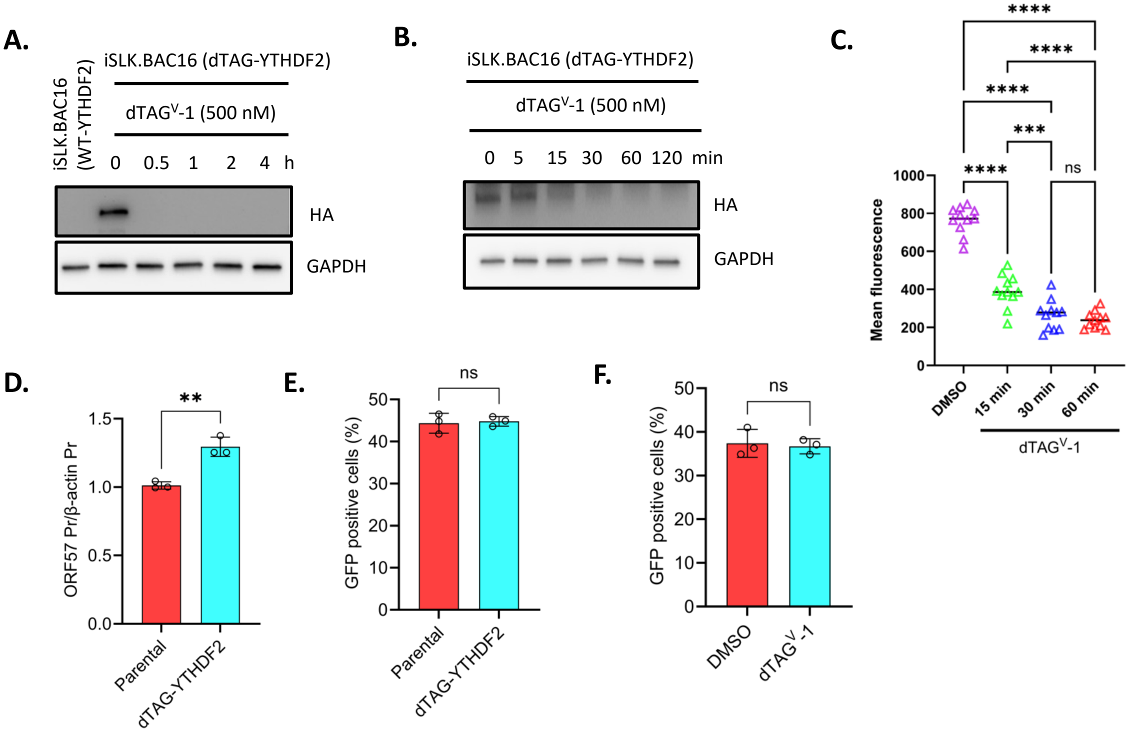


**Figure S3. |** Characterization of the dTAG-YTHDF2 iSLK.BAC16 knock-in line. (**A, B**) Western blot showing degradation of YTHDF2 in dTAG-YTHDF2 iSLK.BAC16 cells at different time points following treatment with $dTAG^V$-1 (500 nM). GAPDH served as a loading control. (**C**) Quantification of mean fluorescence of YTHDF2 from Fig. 3B. Data represent mean ± SD from 11 individual cells. Statistical significance was determined using one-way ANOVA: ***$p < 0.001$, ****$p < 0.0001$; ns, non-significant. (**D**) Quantification of latent KSHV genomic DNA in parental and dTAG-YTHDF2 iSLK.BAC16 cells by qPCR. Viral DNA was detected using ORF57 promoter specific primers, and host DNA was detected using β-actin promoter specific primers. Viral DNA levels were normalized to the corresponding host DNA levels. (**E**) Infectious virion production measured by supernatant transfer assay at 72 h post-reactivation in parental and dTAG-YTHDF2 iSLK.BAC16 cells. (**F**) Supernatant transfer assay at 72 h post-reactivation in parental iSLK.BAC16 cells in the presence and absence of $dTAG^V$-1 (500 nM) treatment. Data in *D–F* represent mean ± SD of three independent experiments. Statistical significance was determined using an unpaired t-test: **$p < 0.01$; ns, non-significant.

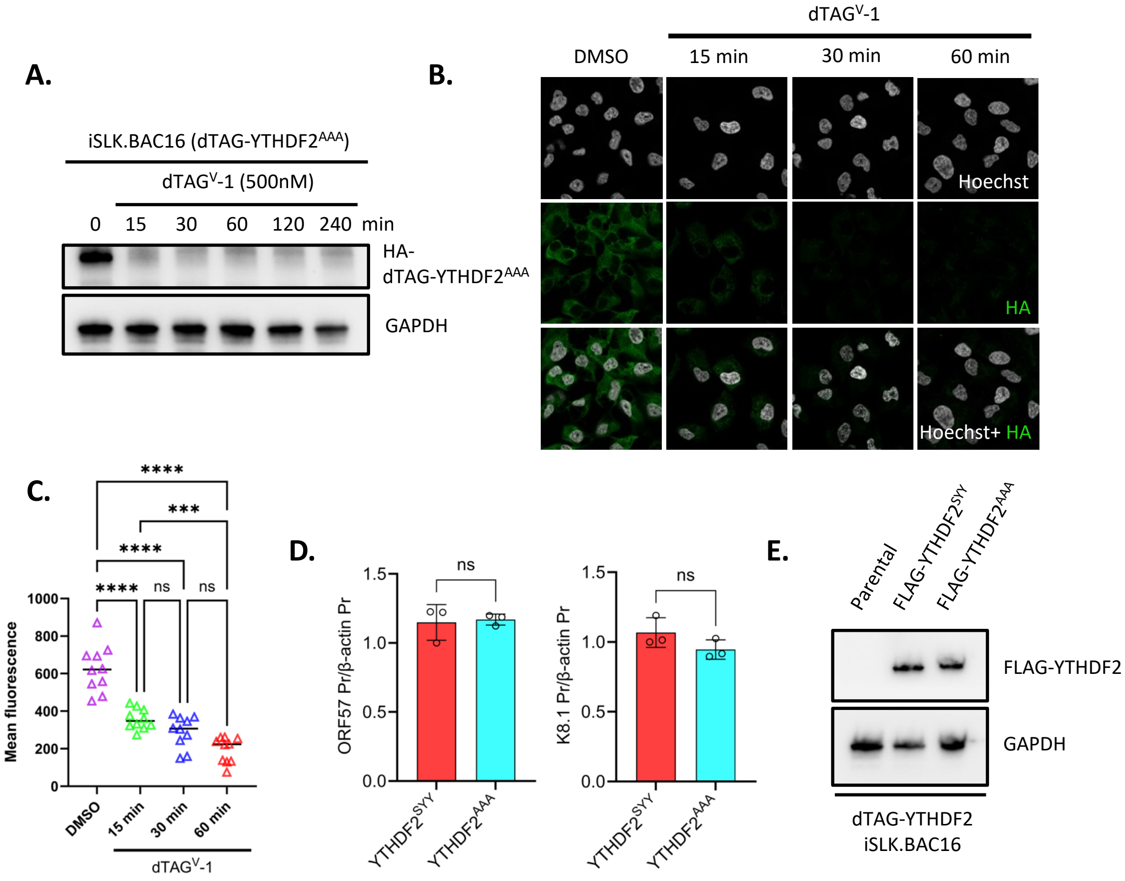


**Figure S4. |** Characterization of the HA-dTAG-YTHDF2$^{AAA}$ iSLK.BAC16 knock-in line. (**A**) Western blot showing degradation of YTHDF2 in HA-dTAG-YTHDF2$^{AAA}$ iSLK.BAC16 cells at different time points following treatment with dTAG$^{V}$-1 (500 nM). GAPDH served as a loading control. (**B**) Immunofluorescence analysis showing degradation of YTHDF2 in HA-dTAG-YTHDF2$^{AAA}$ iSLK.BAC16 cells at different time points following treatment with dTAG$^{V}$-1 (500 nM). (**C**) Quantification of mean fluorescence of YTHDF2 from *B*. Data represent mean ± SD from 10 individual cells. Statistical significance was determined using one-way ANOVA: ***$p < 0.001$, ****$p < 0.0001$; ns, non-significant. (**D**) Quantification of latent KSHV genomic DNA by qPCR in dTAG-YTHDF2$^{SYY}$ and dTAG-YTHDF2$^{AAA}$ iSLK.BAC16 lines. Viral and host DNA were detected using primers against the promoters of viral ORF57 or K8.1 genes and host β-actin gene, respectively. Viral DNA levels were normalized to the corresponding host DNA levels. Data represent mean ± SD of three independent experiments. Statistical significance was determined using an unpaired t-test: ns, non-significant. (**E**) Western blot confirming stable expression of FLAG-YTHDF2$^{SYY}$ or FLAG-YTHDF2$^{AAA}$ in the transduced dTAG-YTHDF2 iSLK.BAC16 line. GAPDH served as a loading control.

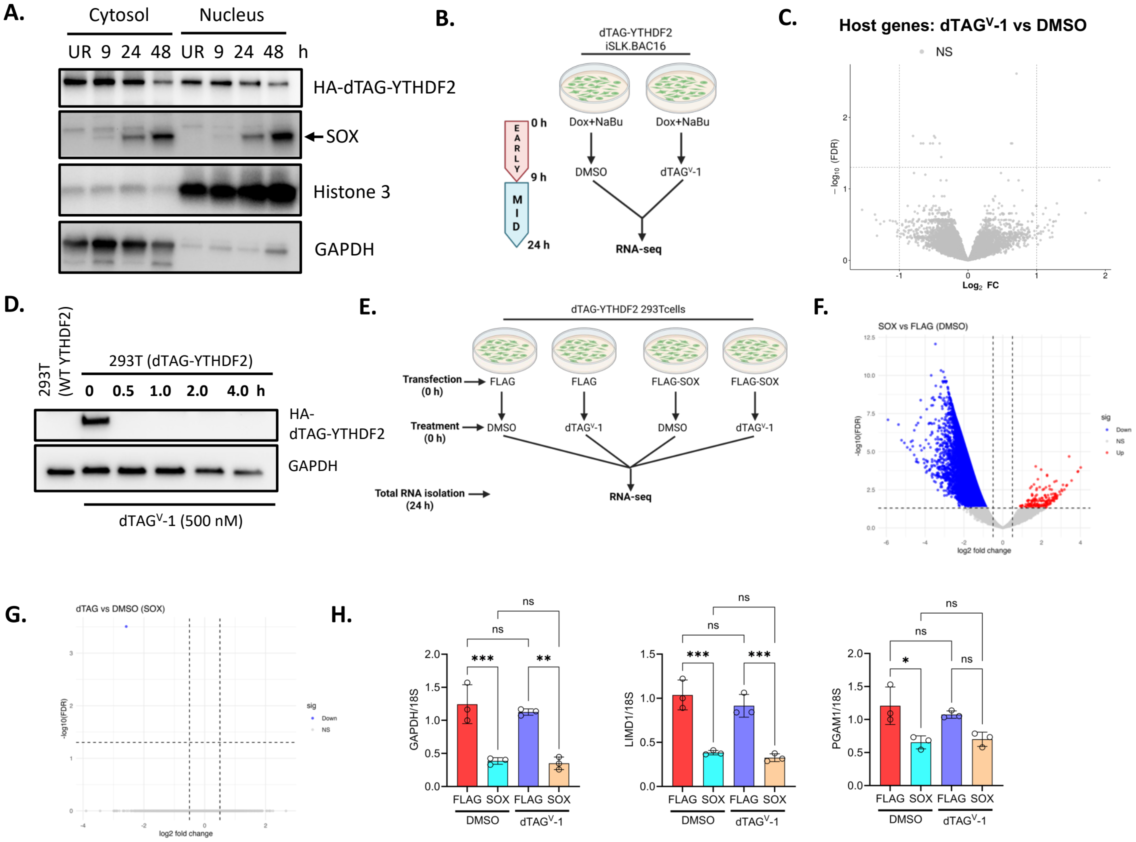


**Figure S5. |** Effect of YTHDF2 on host shutoff. (**A**) Western blot analysis of YTHDF2 and SOX in cytoplasmic and nuclear fractions of dTAG-YTHDF2 iSLK.BAC16 cells at the indicated time points post-reactivation. (**B**) Experimental design for RNA-seq from reactivated cells (https://biorender.com/mqtkdch). (**C**) Volcano plot showing differential host gene expression in reactivated dTAG-YTHDF2 iSLK.BAC16 cells at 24 h, treated with $dTAG^V$-1 vs DMSO during the antiviral window (9-24 h). Differentially expressed genes were defined as those with an FDR $< 0.05$ and $\log_2(FC) \geq 1.0$. (**D**) Immunoblot showing degradation of YTHDF2 in HA-dTAG-YTHDF2 knock-in 293T cells at different time points following treatment with $dTAG^V$-1 (500 nM). (**E**) Schematic of the experimental design for RNA-seq from dTAG-YTHDF2 293T cells overexpressing either FLAG or FLAG-SOX in the presence or absence of YTHDF2 degradation (https://biorender.com/fnc5jb3). (**F**) Volcano plot showing differential gene expression in dTAG-YTHDF2 293T cells expressing SOX vs FLAG under DMSO treatment. (**G**) Volcano plot showing differential gene expression in HA-dTAG-YTHDF2 293T cells expressing SOX under $dTAG^V$-1 vs DMSO treatment. In *F* and *G*, genes were considered differentially expressed if they met the criteria of FDR $< 0.05$ and log2(FC) $\geq 0.5$. (**H**) RT-qPCR analysis of GAPDH, PGAM1, and LIMD1 in HA-dTAG-YTHDF2 293T cells expressing FLAG or FLAG-SOX following treatment with $dTAG^V$-1 or DMSO. Gene expression was normalized to 18S rRNA. Data represent mean ± SD of three independent experiments. Statistical significance was determined using one-way ANOVA: *$p < 0.05$, **$p < 0.01$, ***$p < 0.001$; ns, non-significant.

### Supplementary Tables

**Table S1.** Reagents and antibodies used for the study

| Reagents | Source or reference | Identifiers |
| --- | --- | --- |
| DMEM (1X) | Gibco | 11965-092 |
| FBS | Peak Serum | PS-FB2 |
| Trypsin-EDTA (1X) | Gibco | 25300-054 |
| DPBS (1X) | Gibco | 14190-144 |
| Opti-MEM | Gibco | 31985-070 |
| Poly Jet | SignaGen | 61772 |
| Lipofectamine 3000 | Thermo Fischer | L3000015 |
| Trizol | Thermo Fischer | 15596018 |
| Glycogen | Thermo Fischer | AM9510 |
| Turbo DNase | Thermo Fischer | AM2238 |
| RNasin | Promega | N251B |
| AMV-RT | Promega | M510F |
| PowerUp™ SYBR™ Green Master Mix | Thermo Fischer | 100029284 |
| Phusion High-Fidelity PCR MM | New England Biolabs | M0531S |
| Benzonase Nuclease | Sigma | E1014 |
| Q5 Hot Start High-Fidelity 2X Master Mix | New England Biolabs | M0494 |
| In-Fusion® Snap Assembly Master Mix | Takara Bio | 638948 |
| DpnI | New England Biolabs | R0176L |
| Eco53kI | New England Biolabs | R0116S |
| EcoRI-HF | New England Biolabs | R3101S |
| T4 PNK | New England Biolabs | M0201L |
| T4 DNA ligase | New England Biolabs | M0202L |
| Cas9 nuclease | Integrated DNA Technologies | 10008162 |
| RNase A | Thermo Fischer | EN0531 |
| SYBR Safe | Thermo Fischer | S33102 |
| Purple loading dye (6X) | New England Biolabs | B7025S |
| Dynabeads Protein G | Invitrogen | 10003D |
| Anti-FLAG M2 Magnetic Bead | Sigma | M8823 |
| Ni-NTA agarose beads | Thermo Fischer | R90101 |
| Pierce anti-HA magnetic bead | Thermo Fischer | 88837 |
| 3X FLAG Peptide | Sigma | F4799-25MG |
| Blasticidin | Thermo Fischer | A1113903 |
| Puromycin | Thermo Fischer | A1113803 |
| Hygromycin B | Thermo Fischer | 10687010 |
| Doxycycline | Sigma | D9891 |
| Sodium butyrate | Sigma | 303410 |
| Carbenicillin | Thermo Fischer | BP26485 |
| TCEP | Sigma | 75259 |
| Urea | Sigma | 51456 |
| Iodoacetamide | Sigma | I1149 |
| Trichloroacetic acid | Sigma | T0699 |
| Recombinant FLAG-YTHDF2 | Active Motif | 31573 |
| Recombinant His-YTHDF2 | MedChemExpress | HY-P702576 |
| Recombinant SOX | Hartenian and Mendez et al., 2023 | (1) |
| Anti-FLAG | Sigma | F1804-1MG |
| Anti-YTHDF2 | Proteintech | 24744-1-AP |
| Anti-GAPDH | Cell Signaling | 2118 |

| | | |
|---|---|---|
| Anti-Histone 3 | Cell Signaling | 4499S |
| Anti-PABP1 | Cell Signaling | 4992 |
| Anti-SOX | YenZym | YZ6540 |
| Anti-ORF68 | Gardner and Glaunsinger, 2018 | (2) |
| Anti-ORF6 | Gardner and Glaunsinger, 2018 | (2) |
| Anti-K8.1 | Gardner and Glaunsinger, 2018 | (2) |

**Table S2.** Plasmids used for the study

| Serial No. | Plasmid name | Source or reference | Identifier |
| --- | --- | --- | --- |
| 1 | pcDNA-3×FLAG-YTHDF2(FL)-MCP | this paper | Addgene # |
| 2 | pcDNA-3×FLAG-YTHDF2(NTD)-MCP | this paper | Addgene # |
| 3 | pcDNA-3×FLAG-YTHDF2(CTD)-MCP | this paper | Addgene # |
| 4 | pcDNA-3×FLAG-YTHDF2(Δ1-100)-MCP | this paper | Addgene # |
| 5 | pcDNA-3×FLAG-YTHDF2(Δ1-200)-MCP | this paper | Addgene # |
| 6 | pcDNA-3×FLAG-YTHDF2(Δ1-300/301-380)-MCP | this paper | Addgene # |
| 7 | pcDNA-3×FLAG-YTHDF2(1-100)-MCP | this paper | Addgene # |
| 8 | pcDNA-3×FLAG-YTHDF2(101-200)-MCP | this paper | Addgene # |
| 9 | pcDNA-3×FLAG-YTHDF2(201-300)-MCP | this paper | Addgene # |
| 10 | pcDNA-3×FLAG-YTHDF2(1-50)-MCP | this paper | Addgene # |
| 11 | pcDNA-3×FLAG-YTHDF2(51-100)-MCP | this paper | Addgene # |
| 12 | pcDNA-3×FLAG-YTHDF2(51-100, S58A)-MCP | this paper | Addgene # |
| 13 | pcDNA-3×FLAG-YTHDF2(51-100, Y59A)-MCP | this paper | Addgene # |
| 14 | pcDNA-3×FLAG-YTHDF2(51-100, Y60A)-MCP | this paper | Addgene # |
| 15 | pcDNA-3×FLAG-YTHDF2(51-100, SYY58AAA)-MCP | this paper | Addgene # |
| 16 | pcDNA-3×FLAG-SOX (WT) | this paper | Addgene # |
| 17 | pcDNA-3×FLAG-SOX (D221A) | this paper | Addgene # |
| 18 | pcDNA-3×FLAG-SOX (E244A) | this paper | Addgene # |
| 19 | pcDNA-3×FLAG-SOX (K246A) | this paper | Addgene # |
| 20 | pcDNA-3×FLAG-SOX (P176S) | this paper | Addgene # |
| 21 | pcDNA-3×FLAG-SOX (F179A) | this paper | Addgene # |
| 22 | pcDNA-3×FLAG-SOX (Q129H) | this paper | Addgene # |
| 23 | pcDNA-HA-YTHDF2 | this paper | Addgene # |
| 24 | pCDEF3-SOX (WT) | Muller and Glaunsinger, 2017 | (3) |
| 25 | pMDLg/pRRE | Dull et al., 1998 (4) | Addgene #12251 |
| 26 | pRSV-REV | Dull et al., 1998 (4) | Addgene #12253 |
| 27 | pMD2.G | Didier Trono | Addgene #12259 |
| 28 | lentiCas9-Blast | Sanjana et al., 2014 (5) | Addgene #52962 |
| 29 | lenti-Cas9-YTHDF2-ZeoR | this paper | Addgene # |
| 30 | lenti-Cas9-YTHDF2(S58A, Y59A, Y60A)-ZeoR | this paper | Addgene # |
| 31 | pUC19 | Norrander et al., 1983 (6) | Addgene # 50005 |
| 32 | pCRIS-PITCH-BSD-P2A-dTAG | Nabet et al., 2018 (7) | Addgene # 91792 |
| 33 | pUC19-YTHDF2-HDR-LHA-Blast-P2A-2×HA-FKBP12$^{F36V}$-RHA | this paper | Addgene # |
| 34 | pUC19-YTHDF2(S58A, Y59A, Y60A)-HDR | this paper | Addgene # |

**Table S3.** Primers and sgRNAs used for the generation of donor plasmids

| Donor plasmid | sgRNA/primers | Sequence | DNA source for PCR |
| --- | --- | --- | --- |
| pUC19-YTHDF2-HDR-LHA-Blast-P2A-2×HA-$FKBP12^{F36V}$-RHA | sgRNA | TGAGGATCTGAGAGCCATGT | |
| | LHA-forward | TCCCCGGGTACCGAGTAGTCGAAACCTCGTGGTGC | iSLK.BAC16 cells |
| | LHA-reverse | GGCTCTCAGATCCTCACGGGC | |
| | RHA-forward | GGTGGCGGCGGATCTATGTCGGCCAGCAGCCTCTTGG | |
| | RHA-reverse | GCCAGTGAATTCGAGAAATTAAGGCAGGGCCCGAA | |
| | Blast-P2A-3×HA-dTAG-forward | GAGGATCTGAGAGCCATGGCCAAGCCTTTGTCTCA | pCRIS-PITCH-BSD-P2A-dTAG |
| | Blast-P2A-3×HA-dTAG-reverse | AGATCCGCCGCCACCCGACCC | |
| | Screening-forward | TAGTCGAAACCTCGTGGTGC | Single cell clones |
| | Screening-reverse | AAATTAAGGCAGGGCCCGAA | |
| pUC19-YTHDF2(S58A, Y59A, Y60A)-HDR | sgRNA | ATGGAGGGACTGTAGTAACT | |
| | HA-forward | TCCCCGGGTACCGAGAGCTAAGGCCCATATTCACTGTATC | dTAG-YTHDF2 parental line |
| | HA-reverse | GCCAGTGAATTCGAGGTGGCTGGAGGCAAACTATTG | |
| | iPCR-forward | GCTGCCGCCAGTCCCTCCATTGGCTTCTCC | Precursor donor |
| | iPCR-reverse | GGGTAAGTAGGAATCTGACATGGCA | |
| | WT-screening-forward | CTGCCATGTCAGATTCCTACTTACCCAGTTACTA | Single cell clones |
| | Mutant-screening-forward | GATTCCTACTTACCCGCTGCCGC | |
| | WT/Mutant-screening-reverse | GTGGCTGGAGGCAAACTATTG | |

**Table S4.** List of primers used for qPCR

| Gene | Primer | Sequence |
|---|---|---|
| 18S rRNA | Forward | GTAACCCGTTGAACCCCATT |
| | Reverse | CCATCCAATCGGTAGTAGCG |
| GAPDH | Forward | CTGGGCTACACTGAGCACC |
| | Reverse | AAGTGGTCGTTGAGGGCAATG |
| LIMD1 | Forward | TCCGCTGTGTCATCTGTAATG |
| | Reverse | CCAGCACCTTGTGGTAATCT |
| PGAM1 | Forward | CATCAGTAAGGATCGCAGGTATG |
| | Reverse | CTTCATTCCAGAAGGGCAGAG |
| MAPK8IP3 | Forward | CAGTGGGATCTGAGCAACTATC |
| | Reverse | TGACGTGCACCTTGTTCTT |
| SOX | Forward | GGAGATTCCTACGCTGCTAATC |
| | Reverse | GGTGTCCTTCGCACTTCTT |
| ORF40 | Forward | GACCCACTTTGACGGGATAA |
| | Reverse | GGGCCACACATACTGATCTT |
| OFR44 | Forward | CACCTGCCTGTCGAGTAATAAG |
| | Reverse | CTATGGGAGTCATGTGTGTGAG |
| ORF50 | Forward | GAACTGAAGGCCCAACTCTAC |
| | Reverse | CACACATCTTCCACCACTCTATT |
| ORF56 | Forward | ATCGCTGCCAACACTGAA |
| | Reverse | CGGGCAGGTCAAAGTCTAAT |
| ORF59 | Forward | TCCTGATTGGCCTGGATAAG |
| | Reverse | CCAAAGGCAGGAGAACAAATAG |
| ActB Pr | Forward | GACATCACAAGCACGAAGGC |
| | Reverse | CACCCGATGCTCGTGTTCA |
| ORF57 Pr | Forward | CAGTGTTTTGCCAGCAAGTG |
| | Reverse | GGGCTATTTTGGGAACCTG |
| K8.1 Pr | Forward | GGGAGAACCATGCCAGACTTTG |
| | Reverse | GCATAGGATTAGGAGCGCCAC |

**Table S5.** List of viral transcripts upregulated after YTHDF2 degradation

| Serial No. | Gene symbol | Fold change in expression (logFC) | adj.P.Val |
|---|---|---|---|
| 1. | ORF54 | 1.408596 | 7.72E-07 |
| 2. | ORF65 | 1.035613 | 7.72E-07 |
| 3. | ORF37 | 1.057739 | 7.72E-07 |
| 4. | ORF52 | 1.264732 | 9.56E-07 |
| 5. | ORF39 | 1.085356 | 1.59E-06 |
| 6. | ORF61 | 1.006144 | 1.84E-06 |
| 7. | ORF27 | 1.013752 | 1.88E-06 |
| 8. | ORF74 | 1.223156 | 3.36E-06 |
| 9. | ORF49 | 1.051757 | 7.98E-06 |
| 10. | K8 | 1.075935 | 1.89E-05 |
| 11. | ORF70 | 1.074903 | 1.89E-05 |
| 12. | K12 | 1.01331 | 4.86E-05 |
| 13. | ORF66 | 1.150611 | 6.18E-05 |
| 14. | ORF67 | 1.361605 | 0.000366 |
| 15. | K9 | 1.11597 | 0.000397 |
| 16. | ORF60 | 1.203458 | 0.000538 |
| 17. | ORF29 | 1.240463 | 0.000675 |
| 18. | ORF44 | 1.136575 | 0.000883 |
| 19. | ORF8 | 1.31894 | 0.002362 |
| 20. | ORF59 | 1.159449 | 0.002919 |
| 21. | ORF46 | 1.226567 | 0.004742 |
| 22. | ORF19 | 2.507186 | 0.00531 |
| 23. | ORF25 | 1.747374 | 0.006686 |
| 24. | ORF53 | 1.550921 | 0.007844 |
| 25. | ORF10 | 1.174667 | 0.014545 |
| 26. | ORF56 | 1.5649 | 0.021795 |
| 27. | ORF40 | 1.140676 | 0.023542 |
| 28. | ORF17 | 1.966168 | 0.029272 |
| 29. | ORF30 | 1.870777 | 0.030458 |
